# Light pollution and the flexible predator: Coyote habitat selection across illuminated landscapes

**DOI:** 10.64898/2026.12.10.772961

**Authors:** Laurel E.K. Serieys, Matthew S. Rogan, Jeffrey A. Brown, Justin L. Brown, Summer S. Fink, Joseph W. Hinton, Shane McKenzie, Maureen H. Murray, Sharon A. Poessel, Niamh Quinn, Hunter Slear, Tyler Wheeldon, Christine E. Wilkinson, Stewart Breck, Michael J. Chamberlain, Colleen Cassady St. Clair, Michel T. Kohl, Brent Patterson, Seth P.D. Riley, Christopher J. Schell, Stanley D. Gehrt

## Abstract

Artificial light at night (ALAN) is an increasingly pervasive anthropogenic sensory pollutant, yet its effects on large, mobile carnivores, particularly species that occupy the urban matrix itself rather than its periphery, remain poorly understood. Coyotes (*Canis latrans*) are among the most behaviorally flexible carnivores in North America, routinely inhabiting the urban matrix across a broad gradient of urbanization and ALAN intensity, making them an ideal model system for investigating carnivore responses to artificial illumination. We examined how ALAN, measured as average upward radiance, shaped nocturnal habitat selection of coyotes across five urban study areas (Chicago, Denver, Atlanta, Los Angeles, Edmonton) and three rural ones (Ohio, Georgia-South Carolina, Prince Edward County) in the United States and Canada. Using GPS and VHF locations from 381 individuals collected over 18 years, we fit resource selection functions to test coyote response to ALAN. We tested linear, quadratic, and spline relationships between ALAN and habitat selection for both adults and subadults to characterize the form of coyote responses across the radiance gradient. Non-linear models best described most relationships (15 of 16). Selection for ALAN varied widely across a broad spectrum across study areas and age classes, with postive, neutral, and negative selection observed, particularly across urban areas. Coyotes in rural areas tolerated radiance levels roughly an order of magnitude lower than in urban landscapes. We found divergent responses between subadults and adults across most study areas. Adults tended to respond more moderately than subadults, while subadults tended to respond more strongly in avoidance or selection. However, trends were inconsistent and were instead site-specific. These results show that urban coyotes generally tolerate higher ALAN, but responses depend on age class and local landscape light regimes. The behavioral plasticity underlying coyote success in urban areas extends to one of the most pervasive sensory pollutants in human-dominated landscapes.

## INTRODUCTION

Nocturnal darkness, once a near-universal feature of the natural environment, has progressively eroded across large portions of the Earth’s surface. Artificial light at night (ALAN), emitted by streelights, signage, building and security lighting, homes, and vehicles, is a sensory pollutant that disrupts natural light regimes in ecosystems worldwide (Gaston et al. 2015, Falcón et al. 2020, Jägerbrand and Spoelstra 2023). ALAN is increasing by an estimated 2.2-6% annually (Hölker et al. 2010, Kyba et al. 2017), adding to other pressures from expanding human development, such as land use change and infrastructure networks (Sanderson et al. 2002, Longcore and Rich 2004, Swaddle et al. 2015, Mu et al. 2022). Artificial lighting has spread rapidly, creating a disturbance to natural light regimes unlike anything organisms have experienced in their evolutionary history (Gaston et al. 2015, Swaddle et al. 2015).

Changes to natural light regimes can have many direct and indirect impacts on ecosystems and wildlife (Longcore and Rich 2004, Gaston et al. 2013, Spoelstra et al. 2015). Negative consequences to wildlife and ecosystems include disruptions to pollination networks (Knop et al. 2017), migration (Cabrera-Cruz et al. 2018), herbivory (Bennie et al. 2015), and habitat connectivity (Bliss-Ketchum et al. 2016), immunosuppression (Bedrosian et al. 2011), altered reproduction physiology (Dominoni et al. 2013) and changes in community structure (Sanders and Gaston 2018). The breadth of these disruptions underscores the pervasive influence of ALAN on natural systems. However, ecological responses to artifical light are not strictly negative, which complicates our understanding of ALAN’s broader ecological significance.

Some species and processes may benefit from or become accustomed to altered light environments (Wang et al. 2021, Granados et al. 2026). For example, fledgling success was found to increase in urban barn swallows (*Hirundo rustica*) in Taiwan that nested in areas with higher ALAN intensity. Their tolerance to artificial light likely contributes to their ability to establish and thrive in urban areas (Wang et al. 2021). ALAN also benefits some species that forage at night by allowing them to more effectively locate prey (Dwyer et al. 2013, Creemers et al. 2025). Increased foraging activity around street lights has been widely documented across several bat species (Rydell 1991, 1992, Blake et al. 1994, Polak et al. 2011). The common redshank (*Tringa totanus*), in artificially illuminated environments, used visual rather than tactile prey detection, suggesting that ALAN improved prey detection and selection (Dwyer et al. 2013). Mule deer (*Odocoileus hemionus*) living in the wildland-urban interface in California and the southwestern United States select for elevated light levels possibly because use of well-lit areas increases foraging opportunities for green vegetation in urban areas (Ditmer et al. 2021, Granados et al. 2026). Despite the documented positive and negative effects, numerous questions remain about ALAN impacts on highly mobile, large mammalian vertebrates, particularly in urban environments.

Among mammals, carnivores may exhibit strong behavioral responses to humans (Smith et al. 2017). However, limited research exists on the impacts of ALAN on carnivores, with the few studies that have occurred primarily focused on felids. For example, Barrientos et al. (2023) demonstrated that mountain lion (*Puma concolor*) habitat selection in California, USA is primarily influenced by direct ALAN light sources rather than skyglow, indicating that avoidance of potential human encounters may be a key driver of light landscape selection in this species. A study on caracals (*Caracal caracal*) in Cape Town, South Africa found that caracals, which select for proximity to the urban edge at night (Serieys et al. 2023), avoided direct ALAN but subadults had greater tolerance for artifical light than adults. Further, when foraging, the caracals avoided areas lit by public street lighting (Hickling et al. 2026). Yet both of these felid species tend to inhabit peri-urban areas at the edge of urban landscapes, rarely directly using the urban matrix (Beier et al. 2010, Serieys et al. 2023). How carnivore species that reside within the urban matrix itself respond to ALAN remains uninvestigated.

Unlike felids, coyotes (*Canis latrans*) occupy landscapes ranging from rural to heavily urban, making them uniquely positioned to evaluate how ALAN influences carnivore selection of light. This broad distribution across land use types allows for comparisons of artificial light effects on habitat selection across multiple landscape contexts including urban and rural areas. Coyotes are among the most behaviorally flexible carnivores in North America, capable of rapidly modifying activity patterns, movement behavior, and habitat use in response to novel stimuli (Gehrt and Riley 2010, Breck et al. 2019, Young et al. 2025). This has been demonstrated within urban areas, as coyotes are often nocturnal (Gehrt and Riley 2010) and thus most active during the diel period when ALAN exposure is greatest and its behavioral consequences most likely to manifest. Artificial light is predicted to impact nocturnal species more strongly than diurnal ones, because losing darkness is likely more ecologically limiting than extending light beyond the natural photoperiod for diurnal species (Sanders et al. 2021). Further, urban and rural coyotes can have large home ranges (Gehrt et al. 2009, Hinton et al. 2016, Poessel et al. 2016) so individuals may traverse strong artificial light gradients within their home ranges. Together, these attributes make coyotes an excellent model system for investigating how ALAN may shape carnivore behavior and habitat selection.

We examined how ALAN, measured as average upward radiance, affected coyote habitat selection across metropolitan and rural sites in the United States and Canada. We used a resource selection function framework to test the effects of ALAN while controlling for natural and anthropogenic landscape features and natural moonlight illumination. We investigated coyotes’ form of their relationship with ALAN using three modeling approaches which tested these three hypotheses: Hypothesis 1– coyotes respond consistently to ALAN across its whole range, either increasingly selecting or increasinging avoiding brighter areas (a linear relationship with ALAN), Hypothesis 2 – coyotes benefit from moderate ALAN, for example through easier access to prey or human-associated resources, but avoid high ALAN, where human activity and perceived risk are greatest (a quadratic relationship), and Hypothesis 3– coyote responses reflect several, potentially opposing pressures, such as resource availability and human disturbance, that do not change at the same rate along the ALAN gradient, so we tested a flexible, data-driven response curve (spline). We predicted a non-linear relationship in which coyotes select low to moderate ALAN but avoid high levels, and that avoidance of ALAN would weaken for coyotes living in landscapes with higher ambient ALAN, indicating that they become habituated to those levels. We also predicted that subadult coyotes (between 0-2 years of age) would have a greater tolerance to ALAN than adults because subadult carnivores have been shown to use marginal habitat more often than adults (Mitchell et al. 2015, Serieys et al. 2023, Hickling et al. 2026). Thus, we tested these three hypotheses separately for adults and subadults. Finally, we aimed to address is whether coyote responses to ALAN were generalizable across multiple urban and rural systems.

## METHODS

### Study areas

#### Urban areas

We conducted our study in five urban areas including four United States cities (1) Atlanta, Georgia , (2) Chicago, Illinois, (3) Denver, Colorado, and (4) Los Angeles, California, and one Canadian city (5) Edmonton, Alberta (Figure 1). All study areas comprised a mix of development, agriculture, and various natural land uses. Atlanta’s metropolitan area has a human population of roughly 6.2 million (United States Census Bureau, 2025) and covers 21,694 km^2^, although the study area largely encompassed downtown residential areas (Fink et al. 2026). Data in Atlanta were collected from 2022–2024. The Chicago Metropolitan Area (CMA) represents one of the largest metropolitan regions in North America spanning 28,120 km^2^ with a human population exceeding 9 million. Data used in this study were collected from 2013–2025. The Denver urban area spanned approximately 1,760 km^2^ with a human population of approximately 2.4 million people in 2010 (United States Census Bureau, 2012). Data were collected in Denver between 2012-2014 (Poessel et al. 2016). The Edmonton urban area covers 684.4 km^2^ and sits in the transition zone between the prairie grasslands and the boreal forest. During the study period (Murray and Clair 2017), the human population size was approximately 812,201 (Statistics Canada, 2012). Data were collected in Edmonton from 2009–2013. The Greater Los Angeles metropolitan area covers a total area of 87,940 km^2^ across five counties, making it the largest metropolitan area in the United States based on land area. Data were collected in Los Angeles between 2014–2025 by the National Park Service and Wilkinson et al. 2025.

**Figure 1.**
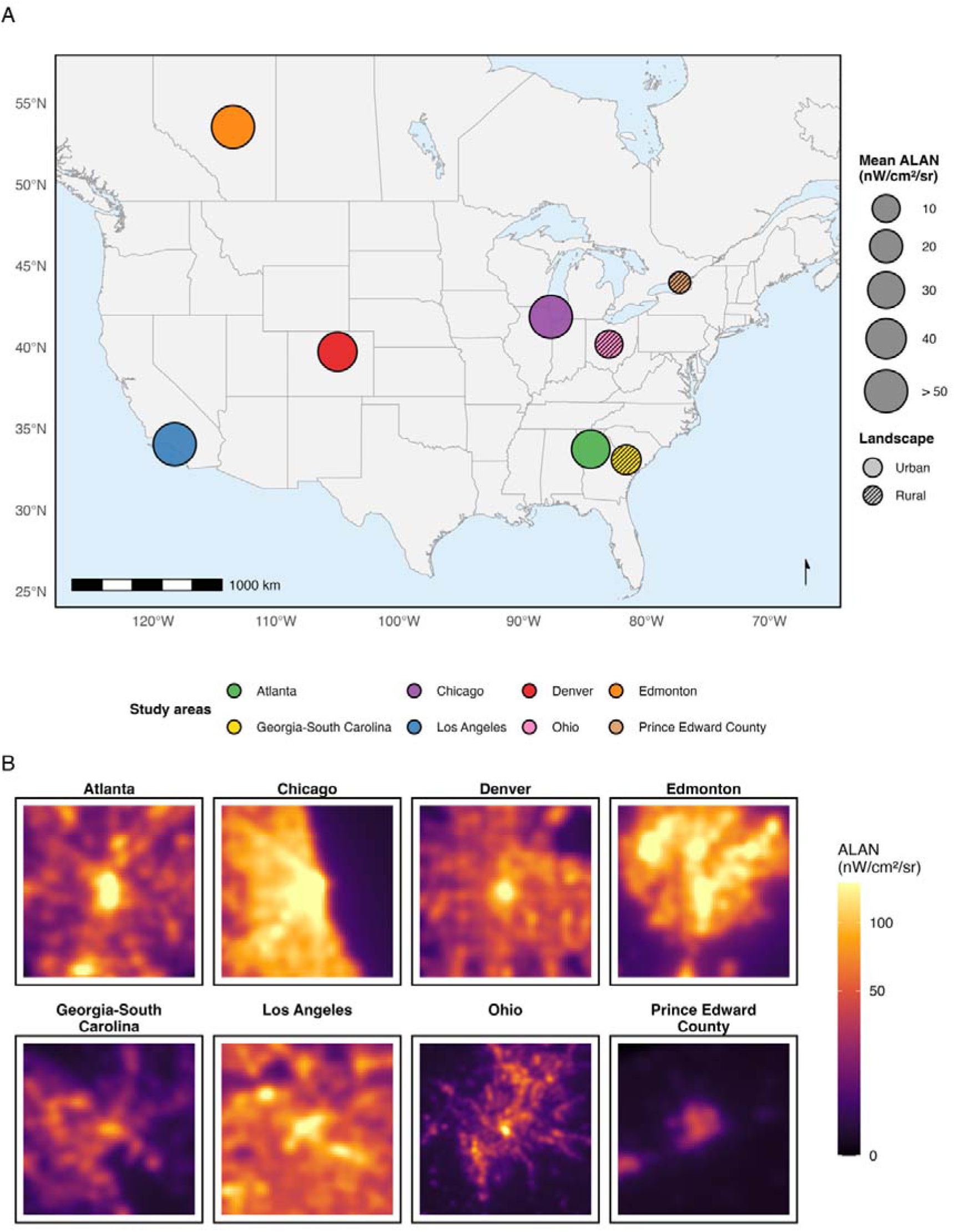
A) Map of the urban and rural study areas scattered across the United States and Canada. Urban study areas include Atlanta, Chicago, Denver, Edmonton, and Los Angeles. Rural study areas are Georgia-South Carolina, Ohio, and Prince Edward County. B) Boxes represent the artificial light at night (ALAN) profile for each study area.

#### Rural areas

We also conducted our study in three rural areas, including (1) Georgia-South Carolina and (2) Ohio in the United States, and (3) Prince Edward County in Canada. The Georgia-South Carolina study area covered roughly 4,100 km^2^ in the southeastern United States. The Georgia-South Carolina landscape contained forests, early successional, and agricultural (pastures, crops, and orchards) areas. Data were collected in this study area between 2015–2017 (Webster et al. 2024). Ohio is located in the midwestern United States with a human population of approximately 11.9 million (United States Census Bureau, 2025). Data were collected across Ohio between 2024–2026. In both Ohio and Georgia-South Carolina, trapping almost exclusively occurred in rural areas with the goal of studying rural coyotes. Prince Edward County (PEC) is located in southeastern Ontario on a large headland in the northeastern region of Lake Ontario. Although technically an island, PEC is connected to the mainland by several bridges, and the broader study area used by coyotes included adjacent mainland areas. PEC covers approximately 1,050 km^2^, and during the study period had a human population of roughly 25,000 residents (Statistics Canada, 2012). The landscape is predominantly rural, with livestock ranching, row crops, and orchards. Data in PEC were collected from 2010–2013 (Wheeldon 2020).

### Capture and collaring

Coyotes were captured using a variety of techniques, including padded foothold traps, cable restraints (or snares), and box traps. Researchers recorded sex, weight, and morphological measurements. Age class (subadult < 2 years; adult ≥ 2 years) was estimated based on tooth wear (Gier 1968). We fit coyotes with Global Positioning System (GPS) collars, and in Chicago we fit coyotes with both very-high frequency (VHF) collars and GPS collars (Supplementary Methods). GPS-collar fix intervals across all studies ranged from 15 min to 7.25 hours. All locations collected were used to estimate home ranges, while the minimum fix interval for the resource selection function (RSF) datasets varied between 1.5–4 hours depending on the fix interval of each contributing study dataset. Institutional animal care approvals and collecting permits for each study area are listed in Supplementary Methods.

### Home range estimation

We estimated 95% autocorrelated kernel density estimation (AKDE) home ranges for each individual using the ‘amt’ package (Signer et al. 2019) in R (R Core Team, 2026) for continuous-time movement modeling (Fleming et al. 2015, Calabrese et al. 2016). Continuous-time movement modeling accounts for autocorrelation in the location data and produces less biased home range estimates even with irregularly sampled data, which allows for comparisons across study areas with varying sampling schedules (Fleming and Calabrese 2017, Silva et al. 2022). For each individual, we fit a continuous-time movement model including independent and identically distributed (IID, no temporal autocorrelation), Ornstein-Uhlenbeck (OU, autocorrelated, range-resident position but uncorrelated velocity), and Ornstein-Uhlenbeck Foraging (OUF, autocorrelated position and velocity, capturing both range residency and short-term directional persistence), each considered with isotropic (spatially symmetric) and anisotropic (directionally variable) covariance structures (Fleming et al. 2014). We selected the best-supported model for each individual based on AIC (Fleming and Calabrese 2017). The best-supported model was then used to compute the 95% AKDE. We excluded individuals with an effective degrees of freedom for area (DOF_area_) below 15, as low DOF indicates insufficient data relative to the estimated position autocorrelation timescale and produces unreliable home range estimates (Noonan et al. 2019, Silva et al. 2022).

### Habitat covariates

To assess the influence of ALAN on the resource selection of coyotes, we considered both natural and anthropogenic landscape covariates including average radiance values for ALAN, human and natural land cover types, and vegetation indices (Supplementary Table S1). Because data spanned 18 years (2009-2026), we sampled land use layers closest in year to each location’s timestamp, and available locations retained the timestamp of their matched used location so that covariates were as temporally accurate as possible. All GIS layers were downloaded from Google Earth Engine (Gorelick et al. 2017) with the exception of the New World Atlas of Artificial Night Sky Brightness (zenith brightness, see below) (Falchi et al. 2016) which was directly downloaded. Information, including resolution and citations, for all GIS layers for each study area are available in Supplementary Table S1. Briefly, we used average normalized difference vegetation index (NDVI) layers spanning 2000-2024. We extracted land cover types including distances from development (low, medium, and high), agriculture, wetlands, grasslands, shrubs, forest, and water from the North American Land Change Monitoring System (NALCMS). We used the NALCMS layer year (2005, 2010, 2015, 2020) closest to each GPS location. We also examined the effects of distances from any paved road. We log-transformed all distance covariates because an animal’s functional response to distance to land uses is rarely linear. With the exception of Chicago which is relatively flat, we downloaded the elevation and slope layers for each study site. We determined whether to use slope or elevation as a covariate by using a model framework (see below) and selected the covariate with the lowest Bayesian Information Criterion (BIC) score (Supplementary Table S2). To extract average radiance values for ALAN, we used the National Oceanic and Atmospheric Administration Visible Infrared Imaging Radiometer Suite Version 2.1 (VIIRS; 458 m resolution) annual layers for the years 2013–2021, and Version 2.2 for years 2022–2025 (Elvidge et al. 2021). For data collected before 2013 or after 2025, we extracted average annual radiance from the layer with the nearest time point. We used a zenith brightness layer (New World Atlas of Artificial Night Sky Brightness) to capture sky glow from atmospheric light propagation (Falchi et al. 2016), although the only year this layer was available was 2015. We controlled for moonlight by retaining each used location’s timestamp across all random locations (see below). We classified all GPS and VHF locations as day or night using the ‘suncalc’ R package (Thieurmel and Elmarhraoui 2022), allowing us to analyze night data specifically.

We assessed multicollinearity among habitat and night light variables using a correlation matrix (see Supplementary Table S2, Supplementary Figures S1-S8) for each study area. All retained covariates had correlation values of |r| ≤ 0.70 (Dormann et al. 2013). We also tested for multicollinearity among predictors using the variance inflation factor (VIF). All VIFs were less than 3, indicating little or no collinearity among covariates (Zuur et al. 2010). All covariates were scaled to have a mean = 0 and standard deviation = 1 across the entirety (both adults and subadults) of the nighttime datasets for each study area.

### Resource selection functions

Resource selection functions (RSFs) quantify resource preferences using spatially explicit predictive models of resource use relative to availability (Manly et al. 2002). We compared used and available resources within the estimated 95% AKDE home ranges among subadults and adults, representing third-order selection (Johnson 1980). We quantified resource availability by randomly sampling 10 points within each individual’s estimated home range for every observed GPS location. Because the number of available points sampled is necessarily finite relative to the continuous availability surface implied by a use-availability design, we assigned used locations a weight of 1 and available locations a large weight (w = 5000) prior to model fitting (Fithian and Hastie 2013). This approach approximates an infinite-background sample and yields slope estimates asymptotically equivalent to an inhomogeneous Poisson point process model regardless of the number of available points sampled (Muff et al. 2020). *We fitted RSFs* using binomial generalized linear mixed models (GLMMs) using the R package ‘glmmTMB’ (Brooks et al. 2017). We included individual as a random effect across all study areas and we included both individual and year as random effects for Chicago and Los Angeles where sampling occurred over > 10 years (Gillies et al. 2006).

RSFs were conducted independently using nighttime data for subadults and adults. To construct models, we tested three types of hypotheses that centered on the form of response to ALAN (linear, quadratic, and natural cubic spline response). For splines, we tested splines with both two and three degrees of freedom (3 and 4 knot). We thus tested a total of 64 models (four model fits across eight study areas for two age classes). To control for other factors that may influence the relationship with ALAN, we included all natural and anthropogenic land uses, as well as zenith brightness, that were not collinear in each study area in the model. We conducted model selection using the Bayesian Information Criterion (BIC, Supplementary Table S3). BIC balances model fit against complexity (i.e., in this case splines) by penalizing models that use more parameters (Schwarz 1978). We report β estimates with 95% confidence intervals calculated from standard errors in figures and Supplementary Tables S4-S11.

### Cross validation

We evaluated RSF predictive performance using k-fold cross-validation following Boyce et al. (2002), in which only used locations were partitioned into 5 random folds while available points representing the landscape were retained in all training sets. For each fold, the RSF was fit using four-fifths of the used locations and all available points, and predicted RSF scores were generated for the used locations that were held out. We then (1) binned predicted values into 10 quantiles based on the landscape score distribution, (2) quantified the number of times that the predicted value for points that were held out fell into each quantile, and (3) calculated the Spearman rank correlation coefficient (r_s_) between the rank of each quantile bin (1 to 10) and the number of used locations in that bin. A model with good predictive performance is expected to produce a strong positive correlation with a value approaching 1.0 indicating robust model performance (Boyce et al. 2002). We report the mean r_s_ ± SD across all five folds.

### Functional response

We tested whether coyotes’ selection for ALAN varied as a function of local radiance availability. We used the following two-step approach because it did not require assuming a common functional form for the radiance-selection relationship across study areas, since top-ranked models selected separately within each of the 8 study areas and age classes varied in functional form (e.g., linear, quadratic, spline). In the first stage, we used each age-class’s top-ranked model for each study area to estimate local selection strength for radiance, quantified as the marginal slope of fitted relative selection strength with respect to the standardized average radiance covariate. This slope was evaluated at that study area’s own mean radiance among available locations for that age class. Marginal slopes and standard errors were extracted using the ‘emmeans’ package (Lenth 2023), which numerically differentiates the fitted relationship, therefore accommodating linear, polynomial, and spline-based model forms within a single framework. Local radiance availability for each study area and age class was defined as the mean raw average radiance among that age class’s own available locations.

In the second stage, we modeled the extracted study-area-level slopes as a function of standardized local radiance availability using weighted linear regression, with weights equal to the inverse variance of each slope estimate; a significant relationship between extracted slopes and availability would indicate a functional response. Adults and subadults were analyzed separately throughout the two stage approach. As a complementary analysis, we also tested for a functional response using a single pooled mixed-effects model across all study areas and individuals. An interaction between individual-level radiance and study-area mean radiance availability was used to test for a linear functional response while controlling for distance to development, distance to water, and NDVI, with random intercepts for study area and uncorrelated random intercepts and slopes for individual animal id nested within study area.

## RESULTS

### Sampling

We sampled a total of 381 unique individuals from five urban study areas and three rural study areas (Atlanta: n_adult_ = 33, n_subadult_ = 15; Chicago: n_adult_ = 93, n_subadult_ = 15; Denver: n_adult_ = 8, n_subadult_ = 15; Edmonton: n_adult_ = 9, n_subadult_ = 10; Los Angeles: n_adult_ = 37, n_subadult_ = 7; Georgia-South Carolina, n_adult_ = 17, n_subadult_ = 35; Ohio: n_adult_ = 9, n_subadult_ = 11; Prince Edward County: n_adult_ = 40, n_subadult_ = 27; Table 1, Supplementary Table S12). The median home range sizes differed substantially between urban and rural areas (median_urban_ = 11.5 km^2^; median_rural_ = 44.1 km^2^). The median period of time that individuals were collared across all studies was 278 days (Supplementary Table S13).

**Table 1.** Sample sizes, radiance values within home ranges and at used locations, and home range area for each study area.

|  |  |  |  | **Radiance within home ranges** |  | **Radiance at used locations** |  | **Home range area (km2)** |  |
| **Classification** | **Study area** | **Age class** | **n** | **Mean (SE)** | **Median** | **Mean (SE)** | **Median** | **Mean (SE)** | **Median** |
|---|---|---|---|---|---|---|---|---|---|
| Urban | Atlanta | Adult | 33 | 32.7 (2.4) | 30.0 | 33.3 (0.1) | 28.8 | 50.2 (20.6) | 12.7 |
|  |  | Subadult | 15 | 35.5 (3.8) | 30.5 | 35.4 (0.2) | 26.6 | 111.8 (51.6) | 17.6 |
|  | Chicago | Adult | 93 | 33.0 (3.5) | 17.9 | 39.0 (0.3) | 15.2 | 29.9 (5.6) | 12.9 |
|  |  | Subadult | 15 | 45.2 (11.0) | 27.8 | 45.5 (0.5) | 18.5 | 17.3 (7.3) | 4.6 |
|  | Denver | Adult | 8 | 17.6 (2.7) | 18.0 | 12.4 (0.1) | 11.5 | 18.3 (7.0) | 11.0 |
|  |  | Subadult | 15 | 19.1 (2.1) | 22.4 | 11.2 (0.1) | 8.5 | 65.1 (28.2) | 11.7 |
|  | Edmonton | Adult | 9 | 81.3 (6.7) | 68.7 | 74.3 (0.3) | 69.3 | 37.3 (13.5) | 24.9 |
|  |  | Subadult | 10 | 70.8 (3.8) | 70.2 | 68.1 (0.2) | 62.9 | 25.7 (13.0) | 8.2 |
|  | Los Angeles | Adult | 37 | 13.6 (2.6) | 7.8 | 14.2 (0.1) | 11.8 | 18.9 (6.3) | 4.7 |
|  |  | Subadult | 7 | 9.6 (3.2) | 8.2 | 12.3 (0.2) | 7.7 | 8.6 (4.2) | 4.1 |
| Rural | Georgia-South Carolina | Adult | 17 | 0.7 (0.1) | 0.6 | 0.7 (0.0) | 0.5 | 57.4 (15.5) | 51.0 |
|  |  | Subadult | 35 | 1.0 (0.2) | 0.6 | 1.0 (0.0) | 0.5 | 1109.9 (877.3) | 75.2 |
|  | Ohio | Adult | 9 | 1.5 (0.5) | 1.1 | 1.7 (0.0) | 0.9 | 106.9 (72.6) | 25.2 |
|  |  | Subadult | 11 | 4.2 (2.0) | 1.8 | 3.4 (0.1) | 1.0 | 105.7 (40.2) | 55.2 |
|  | Prince Edward County | Adult | 40 | 0.4 (0.1) | 0.2 | 0.3 (0.0) | 0.2 | 108.1 (22.6) | 37.1 |
|  |  | Subadult | 27 | 0.2 (0.0) | 0.2 | 0.4 (0.0) | 0.2 | 66.7 (16.3) | 23.1 |

### Habitat selection

Cross validation scores were high, ranging from 0.80 – 0.99 (Table 2). Across all 16 best-fit models, splines (Hypothesis 3) were the most frequently best-supported models for predicting selection for ALAN (13/16) (Supplementary Table S3). We found only one linear avoidant relationship (Hypothesis 1) in rural Ohio adults, and quadratic fits (Hypothesis 2) for Chicago and Los Angeles subadults. Overall, we detected heterogenous trends in the response to ALAN among study areas and age classes (Figure 2).

**Figure 2.**
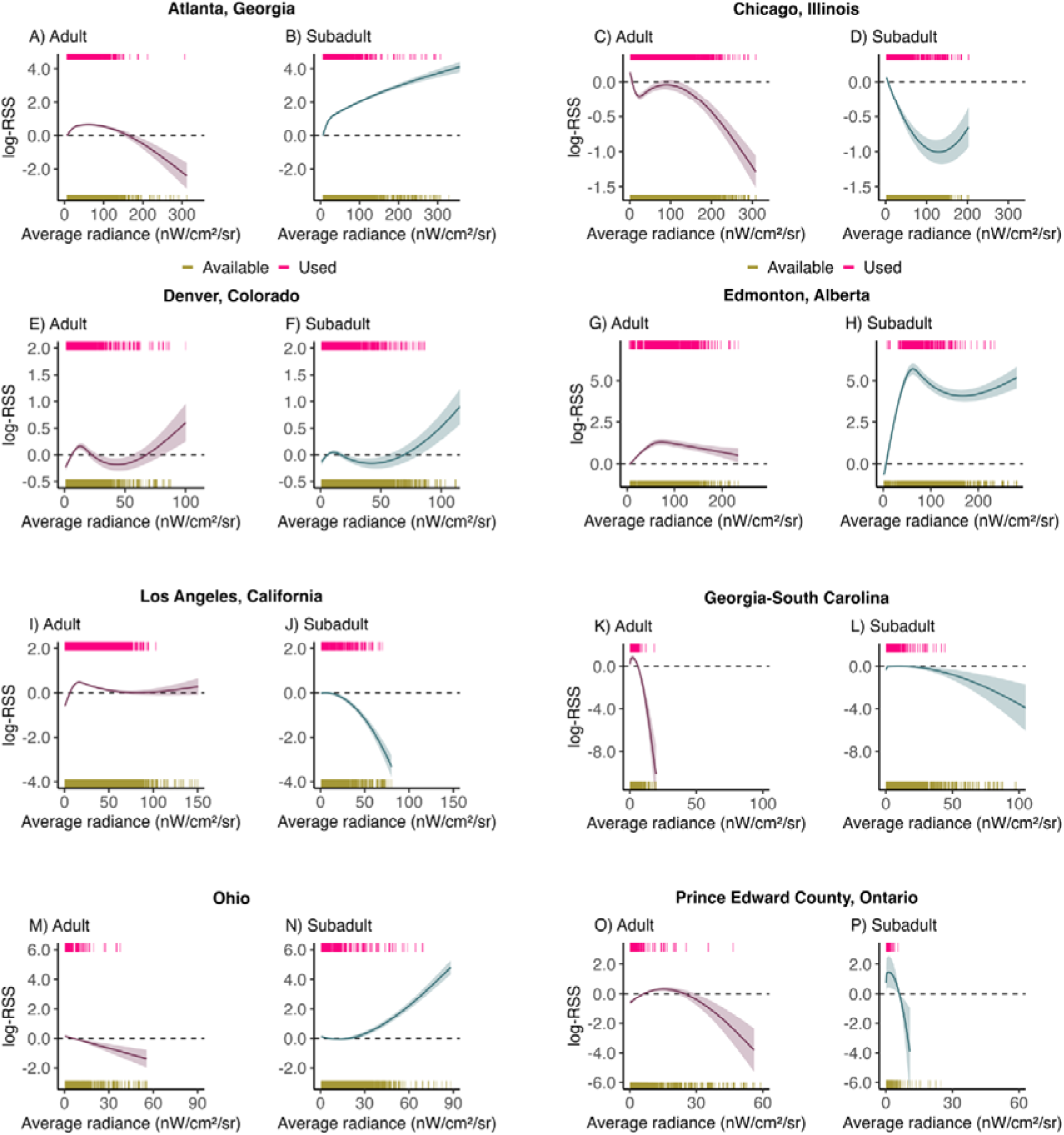
Log-relative selection strength (log-RSS) of coyotes for average radiance (nW/cm²/sr) in urban (Atlanta, Chicago, Denver, Edmonton, Los Angeles) and rural (Georgia–South Carolina, Ohio, Prince Edward County) study areas. Log-RSS compares selection for each radiance value with selection for a shared reference radiance of 6.03 nW/cm²/sr (dashed line), the highest minimum radiance among all study area and age class datasets and comparable to a small town of a few hundred people. Values above the dashed line indicate stronger selection than for the reference, values below indicate weaker selection, and shaded ribbons are 95% confidence intervals. The reference lies at or below the 4th percentile of available radiance in Atlanta and Edmonton, the 17th–31st percentile in Chicago, Denver and Los Angeles, and the 89th–99th percentile in rural areas. Rural curves therefore mainly compare the scarce brighter habitat with dim and dark habitat, whereas urban curves mainly compare brighter habitat with the darkest available. The x- and y-axis ranges differ among study areas.

**Table 2.** Top-ranked model, its representative hypothesis (linear, quadratic, or natural cubic spline), and its cross-validation scores for each study area and age class. Natural cubic splines had either 2 (3-knot) or 3 (4-knot) degrees of freedom (df).

|  |  |  | **K-fold validation** |  |
| **Study Area** | **Age class** | **Hypothesis** | **Observed mean (SD)** | **Random mean (SD)** |
|---|---|---|---|---|
| Atlanta, Georgia | Adult | Spline (df = 3) | 0.99 (0.002) | 0.05 (0.38) |
|  | Subadult | Spline (df = 3) | 0.99 (0.003) | -0.08 (0.32) |
| Chicago, Illinois | Adult | Spline (df = 3) | 0.92 (0.04) | -0.01 (0.33) |
|  | Subadult | Quadratic | 0.92 (0.05) | 0.05 (0.31) |
| Denver, Colorado | Adult | Spline (df = 3) | 0.95 (0.02) | 0.02 (0.32) |
|  | Subadult | Spline (df = 3) | 0.98 (0.02) | -0.05 (0.33) |
| Edmonton, Alberta | Adult | Spline (df = 3) | 0.99 (0.01) | 0.01 (0.33) |
|  | Subadult | Spline (df = 3) | 0.98 (0.01) | 0.06 (0.23) |
| Los Angeles, California | Adult | Spline (df = 3) | 0.99 (0.01) | -0.03 (0.34) |
|  | Subadult | Quadratic | 0.92 (0.03) | 0.01 (0.32) |
| Georgia-South Carolina | Adult | Spline (df = 3) | 0.97 (0.02) | -0.05 (0.34) |
|  | Subadult | Spline (df = 3) | 0.96 (0.03) | -0.02 (0.32) |
| Ohio | Adult | Linear | 0.80 (0.10) | -0.02 (0.33) |
|  | Subadult | Spline (df = 2) | 0.93 (0.04) | 0.00 (0.31) |
| Prince Edward County, Ontario | Adult | Spline (df = 2) | 0.94 (0.04) | 0.04 (0.33) |
|  | Subadult | Spline (df = 3) | 0.86 (0.08) | 0.01 (0.34) |

Relationships between average radiance and log-relative selection strength (log-RSS), evaluated relative to a shared reference of 6.03 nW/cm²/sr (comparable to a small town of a few hundred people; Kyba et al. 2017), varied substantially among study areas and age classes (Figure 2). The shape of the relationship frequently differed between adults and subadults within the same study area, and patterns did not follow a simple urban–rural divide. Because the reference occupied very different positions in each area’s distribution of available radiance, curves describe different contrasts in different landscapes. In urban areas they largely compare brighter habitat with the darkest available, whereas in rural areas, where little habitat was brighter than the reference, they compare the scarce brighter habitat with dim and dark habitat.

In the brightest urban study areas (Atlanta, Edmonton), the reference fell at or below the 4th percentile of available radiance, close to the darkest habitat available. Adults in both cities selected intermediate radiance more than the reference, with log-RSS peaking at 61.0 nW/cm²/sr in Atlanta and 70.1 nW/cm²/sr in Edmonton before declining (Figure 2A, G). However, selection fell below the reference only at the brightest values in Atlanta indicating that the darkest available habitat (e.g., the reference value of 6.03 nW/cm²/sr) was preferred over very bright habitat. The curve for Edmonton adults stayed above the reference throughout the range of available light in Edmonton and the shape of the curve suggests that adults preferred typical brightness in the city (median value of available habitat = 71.0 nW/cm²/sr). Subadults showed stronger positive responses. Selection increased steadily across the full radiance range in Atlanta (Figure 2B) and rose steeply and roughly plateaued at 55 nW/cm^2^/sr in Edmonton (Figure 2H).

In Los Angeles, Denver, and Chicago, where the reference fell lower in the distribution (17th–31st percentile), patterns were more mixed and generally weaker. In Denver, both age classes showed a small peak at low radiance (adult = 13.0 nW/cm^2^/sr; subadult = 10.7 nW/cm^2^/sr), a dip at intermediate values, and increasing selection toward the brightest values. However, effect sizes were small and data were sparse at the bright end; the tail end of the curves for both age classes should thus be interpreted with extreme caution (Figure 2E–F). In Chicago, both age classes selected most radiance values less than the reference (Figure 2C–D). Adults selected less than the reference across the range of available radiance although the effect was weak at low-to-moderate radiance and strong only at the bright end of the available light spectrum. Subadults showed a U-shaped response that remained below the reference throughout. Los Angeles adult peak selection was at relatively dim radiance (16.4 nW/cm^2^/sr) but otherwise showed a largely flat, neutral response at and above the reference (Figure 2I). In contrast, subadults selected brighter habitat progressively less, with no positive selection for light (Figure 2J).

In the rural study areas (Ohio, Georgia–South Carolina, Prince Edward County), the reference exceeded nearly all available habitat (89th–99th percentile), so responses to radiance above the reference rest on comparatively few available locations. As with urban coyotes, responses differed between adults and subadults in all three study areas. Adults in Georgia-South Carolina (peak = 2.1 nW/cm²/sr) and Ohio (peak = 0.41 nW/cm^2^/sr) selected habitat dimmer than the reference (Figure 2K, M) whereas Prince Edward County adults avoided the dimmest habitat (peak = 15.0 nW/cm^2^/sr; Figure 2O). In contrast, Georgia-South Carolina subadults showed a neutral response relative to the reference until 27.6 nW/cm2/sr at which point selection steadily declined (Figure 2L). Ohio subadults showed increasing selection with radiance (Figure 2N). Prince Edward County subadults showed a sharp peak at very low radiance (peak = 1.3 nW/cm²/sr) followed by a steep decline above the reference (Figure 2P).

In four areas where zenith brightness (sky glow from atmospheric light propagation) could be included in models containing both light and landscape covariates, results were again mixed although the results largely tracked what was observed for response to ALAN. In Atlanta (Figure 3A), both age classes selected zenith brightness while in Denver (Figure 3C), both age classes avoided zenith brightness. In Edmonton, both subadults and adults selected for zenith brightness (Figure 3D). In Georgia-South Carolina, adults avoided zenith brightness while subadults selected for it (Figure 3F).

**Figure 3.**
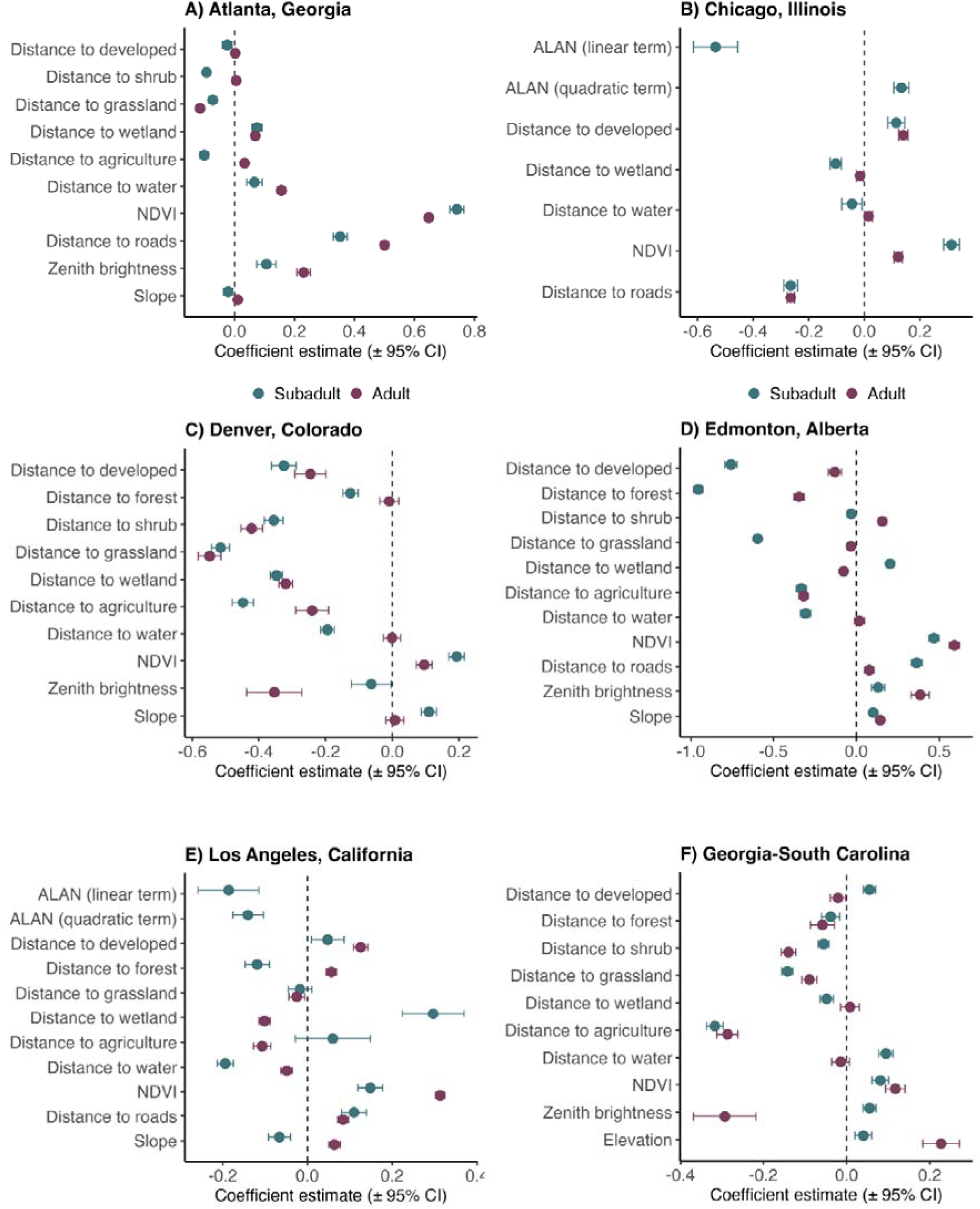
Forest plots for six study areas, five urban and one rural (Georgia-South Carolina). Distance covariates should be interpreted as negative values indicating a selective relationship, and positive estimates indicating an avoidant relationship. Because the values associated with the knots of splines are difficult to interpret, where a spline for the ALAN covariate was best-fit for a study area or age group, it is not represented in the forest plot but should be evaluated based on effect plots in Figure 2. Where values cross zero, the relationship is not significant.

As with selection for ALAN, with respect to selection or avoidance trends for other landscape covariates (Figures 3-4; Supplementary Tables S4-S11), results were also generally inconsistent. The most consistent result was selection for NDVI, indicating that even at night, coyotes select for vegetated areas. Across half of the study areas, coyotes avoided developed areas while across most study areas, coyotes selected for proximity to agriculture. Generally coyotes selected for proximity to natural landscape features including forest, shrub, grassland, and wetland across most study areas where these covariates were included in models (i.e., not colinear with other covariates) (Figures 3-4; Supplementary Tables S4-S11).

**Figure 4.**
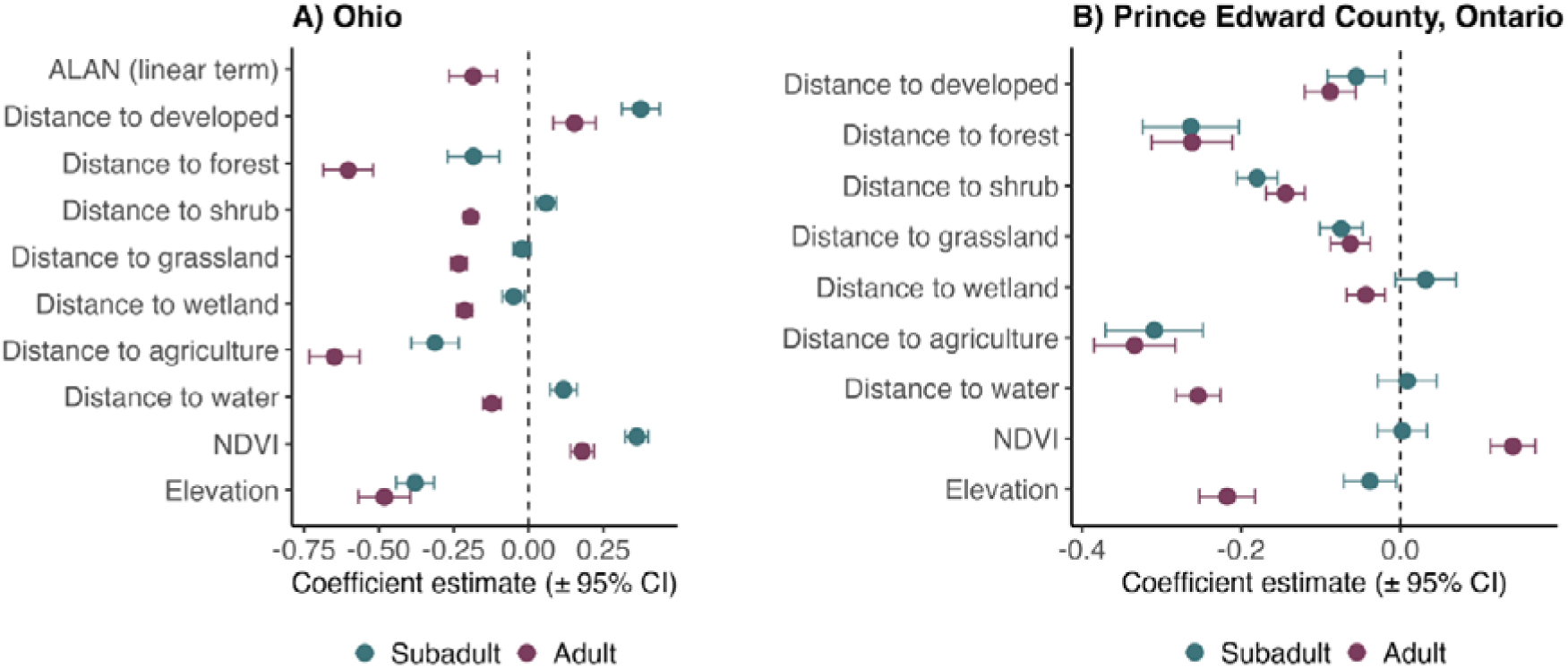
Forest plots for two rural study areas. Distance covariates should be interpreted as negative values indicating a selective relationship, and positive estimates indicating an avoidant relationship. Because the values associated with the knots of splines are difficult to interpret, where a spline for the ALAN covariate was best-fit for a study area or age group, it is not represented in the forest plot but should be evaluated based on effect plots in Figure 2. Where values cross zero, the relationship is not significant.

### Functional response

The weighted second-stage regression revealed no evidence that selection strength for radiance was systematically related to local radiance availability among adults (β = 0.03, 95% CI: –0.18 – 0.24, df = 6; Supplementary Figure S9) or subadults (β = –0.22, 95% CI: –0.59 – 0.15, df = 6; Supplementary Figure S10). This null pattern was corroborated by a complementary, single-step linear model, which similarly found no significant interaction between individual radiance use and study-area mean radiance availability among adults (β = −0.19, 95% CI: –0.44 – 0.05) or subadults (β = −0.24, 95% CI: –0.74 – 0.25).

## DISCUSSION

Across eight study areas spanning gradients of urbanization and 17 years of data, coyote selection for artificial light was rarely linear within sites and rarely consistent among them. This supports our overarching prediction that the species does not respond to artificial light as a simple, proportional cue but responds to it in a non-linear, context-dependent manner. We observed selection to decline monotonically from the dimmest habitat in five of 16 cases, peak at an intermediate radiance before falling below the reference in four cases, increase to the brightest radiance sampled in four cases, and peak intermediately while remaining above the reference throughout in three cases. Responses often differed between age classes, with subadults sometimes more tolerant of or sometimes less tolerant of brightly lit areas compared with adults. These patterns primarily support our third hypothesis and are consistent with the broader argument that ALAN operates less like a uniformly aversive stimulus and more like other anthropogenic landscape features to which behaviorally flexible carnivores respond according to local costs and benefits (Bateman and Fleming 2012, Gaston et al. 2013). Together, these findings suggest that ALAN tolerance in this species is shaped by both landscape-level exposure and life-history stage and potentially social status, given that subadult coyotes are generally subordinates that may also be transients or dispersers (Gese et al. 1996, Hinton et al. 2016, Morin and Kelly 2017).

### Urban response to ALAN

Across urban areas, responses to ALAN ranged from positive (Atlanta and Edmonton subadults), to weak or neutral (Denver, Los Angeles adults), to negative (Chicago, Los Angeles subadults). The most striking pattern was in Atlanta and Edmonton subadults, which selected increasingly bright habitat more than the darkest habitat available across the full range of radiance above the reference. This contrasts with the prevailing view of nocturnal carnivores as darkness-seekers (Longcore and Rich 2004) and with light-averse taxa such as bats, whose activity declines even at low light levels (Stone et al. 2009, 2012, Sordello et al. 2025). For some urban coyotes, artificial light may therefore be less a cost to avoid than a landscape feature to exploit. One plausible mechanism for the active selection of well-lit areas by some urban coyotes is enhanced foraging efficiency. Artificial light can improve prey detection (Dwyer et al. 2013, Creemers et al. 2025) and access to productive foraging patches (Ditmer et al. 2021, Granados et al. 2026). “Light-exploiting” behavior is typically tied to foraging opportunity (Gaston and Bennie 2014). Similarly, brighter lunar conditions are thought to improve visual performance, enhance navigation, and increase foraging efficiency in certain taxa (Cheng et al. 2026). As dietary generalists (Gehrt and Riley 2010), urban coyotes may benefit sufficiently from commensal rodents, invertebrates, domestic pets, and anthropogenic food in well-lit commercial and residential areas (Blake et al. 1994, Polak et al. 2011). Selection for lit areas does not necesarilly mean that ALAN is cost-free, however. Chicago coyotes using the most developed areas had higher hair cortisol (Robertson et al. 2023), and artifical light elevates glucocorticoids in other taxa (Ouyang et al. 2015, Russ et al. 2015, Bumgarner and Nelson 2021, Vardi-Naim et al. 2022). Future studies could investigate the physiological costs of artificial light exposure.

Adults in Atlanta and Edmonton showed a different pattern. Selection peaked at intermediate radiance and declined at higher values, falling below the reference only at the brightest values in Atlanta and remaining above it in Edmonton. These adults appear to tolerate, or benefit from, moderately lit areas (possibly park edges and greenways), while selecting the most intensely lit areas less. This interpretation is supported by other covariates in the same models: coyotes in our urban sites consistently selected natural areas and areas with higher NDVI. In Edmonton, subadults selected proximity to urban development more strongly than adults did, mirroring their stronger selection for artificial light. Lower selection by adults at the brightest values may reflect wariness of the high-activity human zones where radiance peaks, such as commercial districts and dense residential areas. Coyotes may perceive humans as “apex” predators whose detection they seek to avoid (Clinchy et al. 2016, Suraci et al. 2019), so responses to ALAN may depend on how strongly light signals human risk. However, there is evidence that urban coyotes are bolder and more exploratory than rural coyotes (Breck et al. 2019, Young et al. 2025) and urban coyotes also face little hunting pressure. Chronic exposure to human infrastructure may therefore weaken ALAN as a reliable cue of risk (Sih et al. 2011, Samia et al. 2015, Schell et al. 2018).

Age-class differences were not consistent in direction. Subadults, as the competitively subordinate age class (Gese et al. 1996), might be expected to tolerate risk-associated stimuli such as artificial light more readily (Hickling et al. 2026), and this fits Atlanta and Edmonton. In Los Angeles, however, where adults were largely neutral toward ALAN, subadults avoided ALAN, selecting brighter habitat progressively less. Artificial light tolerance therefore does not appear to be fixed by life stage and may instead depend on local context and accumulated experience. Adults with established territories may have learned which illuminated areas are safe and resource-rich (Ditmer et al. 2021), whereas younger, possibly dispersing individuals may lack that knowledge in some cities. This is consistent with broader arguments that ALAN’s ecological effects depend on exposure history, life stage, and local ecological context rather than following uniform dose–response relationships (Gaston et al. 2013, Gaston and Bennie 2014).

Chicago was the clearest exception to tolerance. Both age classes selected illuminated habitat less than the reference, with adults selecting against ALAN more weakly at moderate radiance and more strongly at the brightest values. Avoidance of artificial light has been documented in other taxa and is often attributed to predation risk (Bird et al. 2004, Farnworth et al. 2018, Ditmer et al. 2021, Hickling et al. 2026). For Chicago coyotes, ALAN may act as a cue of human activity, and avoidance may reflect a trade-off between refuge and access to resource subsidies. Together with the positive selection in Atlanta and Edmonton and the weak responses in Denver, this indicates that there is no single “urban coyote” response to ALAN. Instead, each study area showed a distinct combination of direction, magnitude, and statistical certainty, suggesting that artificial light tolerance in coyotes is shaped as much by city-specific conditions as by any general rule of carnivore behavior.

### Rural ALAN response

In contrast to the nuanced responses observed in urban settings, adult rural coyotes in Georgia-South Carolina and Ohio showed avoidance of illuminated areas at night. In contrast, subadults in Ohio showed increasing selection across the available light range, as seen in subadult coyotes in Atlanta. Subadults in Prince Edward County did show selection for dim light, but steep avoidance of brighter areas while subadults in Georgia-South Carolina showed a neutral response at dim lights which shifted to avoidance at brighter radiances. These findings align with with the pattern documented in mountain lions in California, which selected the darkest microsites at the urban-wildland interface (Ditmer et al. 2021). In the rural landscapes that we studied, coyotes can be hunted year-round with no bag limits. Thus, where ALAN is spatially rare and concentrated around isolated anthropogenic features, any artificial light source may function as a reliable cue for human presence and the associated risk of death. Selection for dim habitat in these landscapes may be a learned or innate response that would be adaptive in environments where ALAN and human activity are tightly coupled (Smith et al., 2017). The disparate result of selection of light by Ohio subadults may indicate that even rural subadults are willing to not only tolerate, but select for, ALAN possibly reflecting increased foraging efficiency as observed in other species (Polak et al. 2011, Dwyer et al. 2013, Granados et al. 2026).

### No evidence of a functional response

Despite pronounced variation in how individual coyotes selected for artificial light across our eight study areas, we found no evidence that this variation reflected a functional response to local radiance availability. This result was consistent across two methodologically distinct tests: a two-stage analysis that preserved each study area’s own, often nonlinear, selection function, and a complementary linear interaction between individual- and landscape-level radiance. However, this null result is itself informative. A functional response is often suggested as the simplest explanation for marked population-level variability in resource selection based on the logic that animals adjust their selection in proportion to local resource abundance (Mysterud and Ims 1998, Beyer et al. 2010, Matthiopoulos et al. 2011). Our findings suggest this explanation does not hold for radiance in our study system. Instead, the heterogeneity we observed more likely reflects other sources of variation such as differences in local socioecological context (e.g., human tolerance of coyotes, hazing or lethal management practices), the spatial configuration or spectral quality of artificial light not captured by intensity alone, co-occurring resources such as anthropogenic food subsidies or prey distribution, or individual- and age-class-specific behavioral plasticity. However, because our design included only eight study areas, statistical power to detect a true functional response was limited, so these results are best interpreted as an absence of evidence for a functional response rather than evidence against one.

### Behavioral plasticity and the urban light environment

Our results are consistent with behavioral flexibility being an important mediator of how some wildlife species interact with ALAN (Gaston et al. 2015, Jägerbrand and Spoelstra 2023). The observation that some urban coyotes and subadults in rural Ohio actively select for illuminated areas while (other) rural conspecifics tend to avoid them suggests that coyote populations have undergone context-dependent shifts in their relationship with artificial light. This process is likely facilitated by the remarkable behavioral plasticity that distinguishes coyotes from other larger carnivores in North America (Gehrt and Riley 2010, Breck et al. 2019, Young et al. 2025). While we cannot distinguish with our observational framework whether this plasticity represents individual habituation, population-level selection for ALAN-tolerant phenotypes, or some combination of both, the magnitude and consistency of the urban-rural differences indicates that landscape exposure history plays a strong role in shaping responses to ALAN. Future studies to disentangle coyote relationship with ALAN could pair GPS/accelerometer collars with individual light-level loggers yielding direct exposure histories rather than estimates inferred from the landscape; remote camera arrays with point-source lighting added or removed at bait or travel-corridor sites would offer a non-invasive in situ manipulation; and population genomic comparisons of urban and rural coyotes at circadian-clock gene loci (e.g., PER, CLOCK, ARNTL/BMAL1) (Takahashi 2017) could test for selection signatures consistent with a phenotype tolerant of artificial light.

## Conclusion

The finding that rural coyotes tended to avoid ALAN while urban coyotes may tolerate or select for it has applied implications for wildlife management in mixed-use landscapes. As urban areas expand and rural-urban interfaces become more common, coyote populations increasingly inhabit light gradients spanning orders of magnitude. Because coyotes did not uniformly avoid ALAN, indiscriminate reduction of lighting is unlikely to be necessary to mitigate ALAN’s effects on this species. Instead, our results point to the importance of maintaining a heterogeneous light landscape, with darker patches such as riparian corridors, park interiors, and greenways embedded within illuminated urban and suburban matrices. These darker patches can continue to serve as movement corridors and lower-risk refugia, particularly for adults and for coyotes in less urbanized settings. Where reduction of ALAN is pursued for other conservation goals, such as protecting migratory birds or insects (Cabrera-Cruz et al. 2018, Owens et al. 2020), our results suggest such measures are unlikely to handicap coyotes and may create additional dark refugia that benefit the more light-averse coyotes. Shielding, dimming, reduced blue-spectrum content, and reduced uplight in fixtures near park and greenway boundaries (Falchi et al. 2011, Gaston et al. 2012) are consistent with the growing set of dark-sky-oriented lighting standards (DarkSky International and Illuminating Engineering Society 2020). These measures would reduce skyglow propagation into darker refugia without necessarily eliminating the direct lighting elsewhere in the matrix that some coyotes appear able to tolerate or even select for.

## ACKNOWLEDGMENTS

Financial, logistical support, and facilities were provided by Cook County Animal and Rabies Control, Max McGraw Wildlife Foundation, the Forest Preserve District of Cook County, the U.S. Department of Agriculture, Wildlife Services, National Wildlife Research Center, the Ecology Center at Utah State University, a Federal Wildlife Restoration grant, Alabama Department of Conservation and Natural Resources, Georgia Department of Natural Resources—Wildlife Resources Division, South Carolina Department of Natural Resources, the Warnell School of Forestry and Natural Resources at the University of Georgia, the U.S. Department of Energy under Award Nos. DE-EM0004391 and DE-EM0005228, the LA County Productivity Investment Fund in collaboration with LA County Agricultural Commissioner Weights and Measures, the Natural Sciences and Engineering Research Council of Canada, the Alberta Conservation Association, the National Science Foundation, the Georgia Department of Natural Resources, and the Ohio Division of Wildlife. We thank the many field assistants, private landowners, and trappers that supported this research. Any use of trade, firm, or product names is for descriptive purposes only and does not imply endorsement by the U.S. Government.

## DATA AVAILABILITY STATEMENT

Nonsensitive data are available at Figshare: https://figshare.com/s/a23371eae2b077dc785a. Code is currently available on Github: https://github.com/laurelserieys/coyote-artificial-light-at-night and will be made available through Zenodo after all revisions are complete. Location data are considered sensitive and are not publicly available.

