## Supplemental Figures for "Light pollution and the flexible predator: Coyote habitat selection across illuminated landscapes"

Supplementary Figure S1. Correlogram showing values for Pearson correlations between covariates in Atlanta. Where values exceeded |r| > 0.7, covariates were considered collinear.

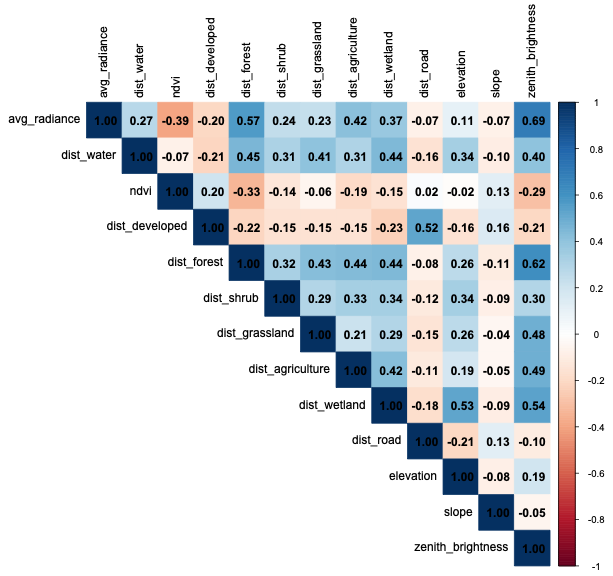

Supplementary Figure S2. Correlogram showing values for Pearson correlations between covariates in Chicago. Where values exceeded |r| > 0.7, covariates were considered collinear.

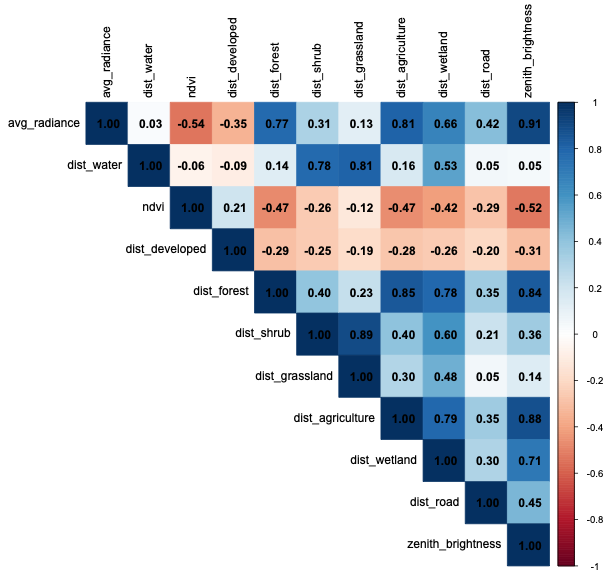

Supplementary Figure S3. Correlogram showing values for Pearson correlations between covariates in Denver. Where values exceeded |r| > 0.7, covariates were considered collinear.

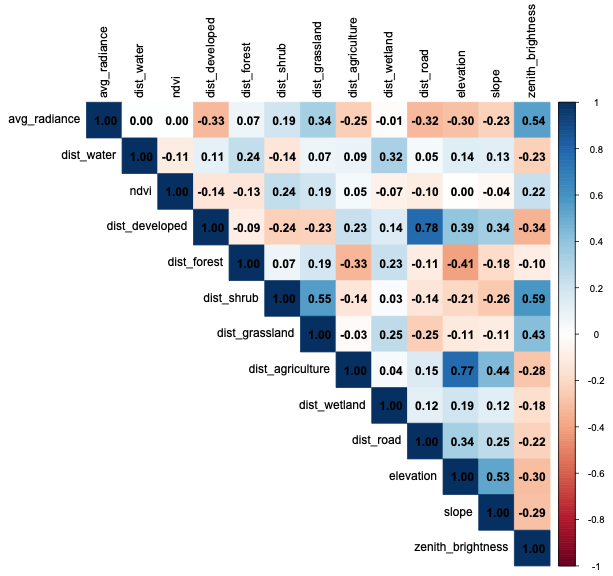

Supplementary Figure S4. Correlogram showing values for Pearson correlations between covariates in Edmonton. Where values exceeded |r| > 0.7, covariates were considered collinear.

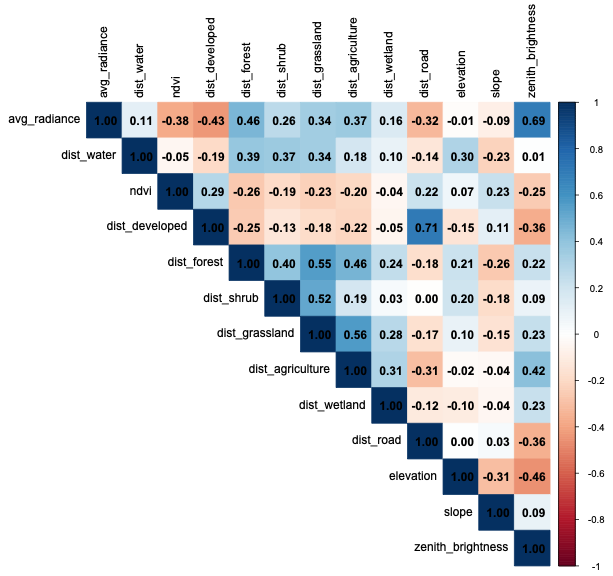

Supplementary Figure S5. Correlogram showing values for Pearson correlations between covariates in Georgia-South Carolina. Where values exceeded |r| > 0.7, covariates were considered collinear.

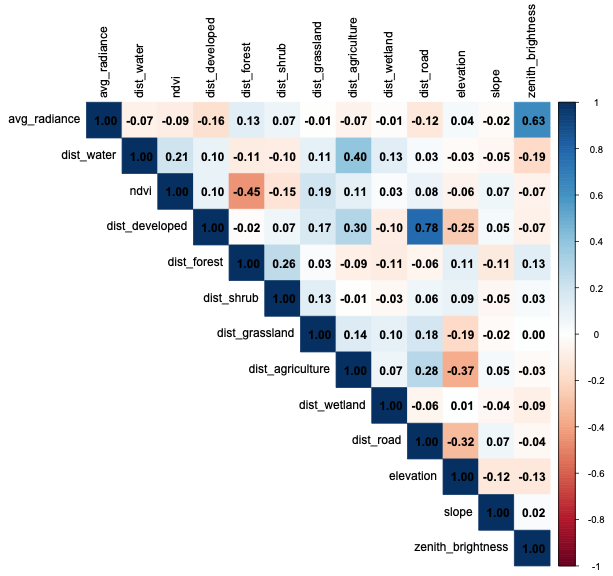

Supplementary Figure S6. Correlogram showing values for Pearson correlations between covariates in Los Angeles. Where values exceeded |r| > 0.7, covariates were considered collinear.

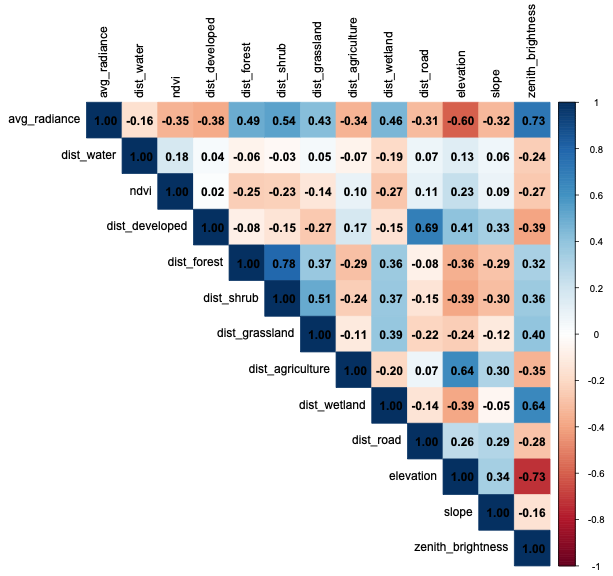

Supplementary Figure S7. Correlogram showing values for Pearson correlations between covariates in Ohio. Where values exceeded |r| > 0.7, covariates were considered collinear.

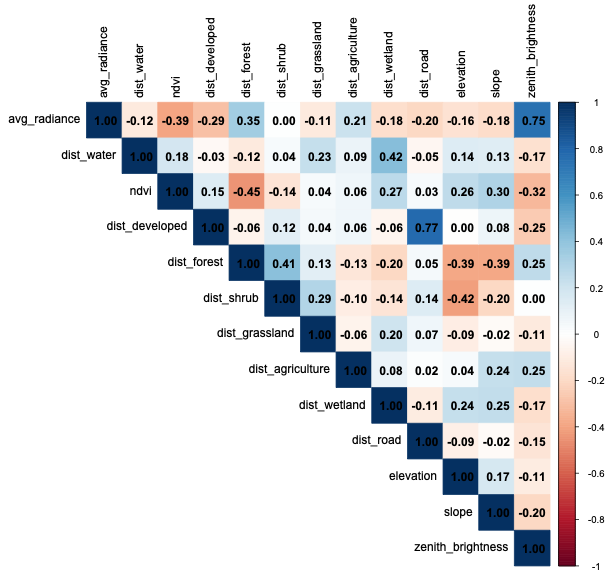

Supplementary Figure S8. Correlogram showing values for Pearson correlations between covariates in Prince Edward County. Where values exceeded |r| > 0.7, covariates were considered collinear.

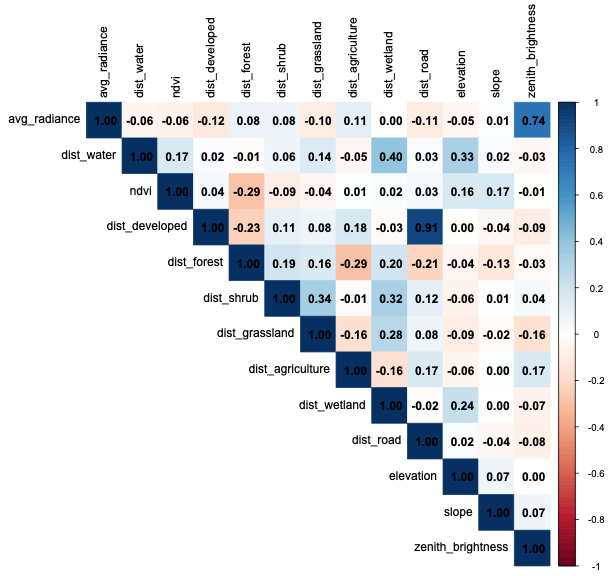

Supplementary Figure S9. Relationship between local radiance availability and adult coyotes’ site-level selection strength for radiance, derived from the two-stage functional response analysis. Each point represents one study area’s extracted marginal slope of relative selection strength with respect to standardized average radiance, evaluated at that site’s own mean radiance among available locations; point size reflects the precision (inverse variance) of each slope estimate, and vertical bars show ±1 standard error. The solid line and shaded band show the weighted linear regression fit (±95% CI) of slope on standardized mean radiance availability across the eight study areas. The dashed horizontal line marks a slope of zero. No significant relationship was detected, indicating no evidence of a functional response in radiance selection among adults.

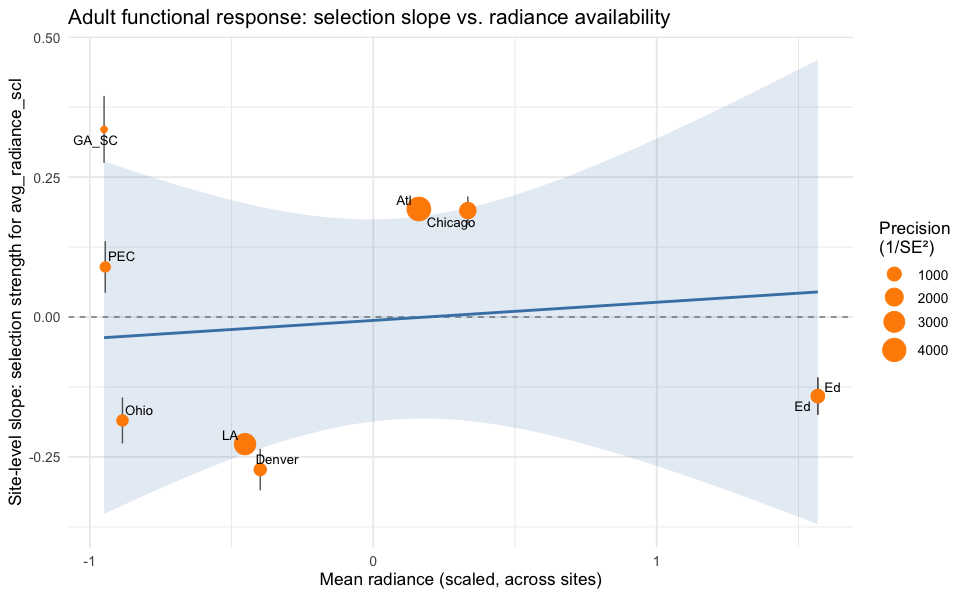

Supplementary Figure S10. Relationship between local radiance availability and subadult coyotes’ site-level selection strength for radiance, derived from the two-stage functional response analysis. Each point represents one study area’s extracted marginal slope of relative selection strength with respect to standardized average radiance, evaluated at that site’s own mean radiance among available locations; point size reflects the precision (inverse variance) of each slope estimate, and vertical bars show ±1 standard error. The solid line and shaded band show the weighted linear regression fit (±95% CI) of slope on standardized mean radiance availability across the eight study areas. The dashed horizontal line marks a slope of zero. No significant relationship was detected, indicating no evidence of a functional response in radiance selection among subadults.

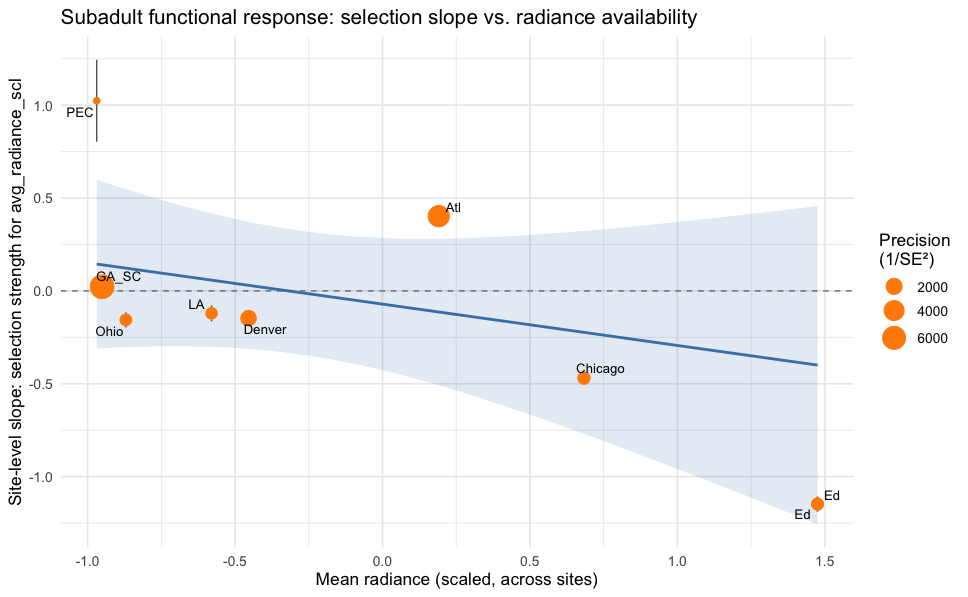
