## Supplemental Tables for "Light pollution and the flexible predator: Coyote habitat selection across illuminated landscapes"

Supplementary Table S1. GIS layers used in this study.

| **Layer** | **Function** | **Resolution** | **Years** | **Full Citation** |
| --- | --- | --- | --- | --- |
| Visible Infrared Imaging Radiometer Suite (VIIRS) Annual layer | Artificial light at night | 458 m | V2.1: 2013–2021; V2.2: 2022–2025 | [Elvidge, C.D., Zhizhin, M., Ghosh, T., Hsu, F.C., & Taneja, J. (2021). Annual time series of global VIIRS nighttime lights derived from monthly averages: 2012 to 2019. Remote Sensing, 13(5), 922. https://doi.org/10.3390/rs13050922](https://doi.org/10.3390/rs13050922) |
| New World Atlas of Artificial Night Sky Brightness | Zenith brightness | 928 m (30 arc seconds) | 2015 | [Falchi, F., Cinzano, P., Duriscoe, D., Kyba, C.C.M., Elvidge, C.D., Baugh, K., Portnov, B.A., Rybnikova, N.A., & Furgoni, R. (2016). The new world atlas of artificial night sky brightness. Science Advances, 2(6), e1600377. https://doi.org/10.1126/sciadv.1600377](https://doi.org/10.1126/sciadv.1600377) |
| North American Land Monitoring System (NALCMS) | Land use | 2005: 250 m; other years: 30 m | 2005, 2010, 2015, 2020 | [Commission for Environmental Cooperation. 2020. Land Cover, 2010 (Landsat, 30m) — North American Environmental Atlas, Edition 2.0. Montreal, Canada: CEC. Available at: https://www.cec.org/north-american-environmental-atlas/land-cover-2010-landsat-30m/](https://www.cec.org/north-american-environmental-atlas/land-cover-2010-landsat-30m/) |
| TIGER/Line Roads (USA only) | Roads | 30 m | NA |  |
| Road Network File (Canada only) | Roads | 30 m | 2012 | [Statistics Canada. (2012). Road Network File (Catalogue no. 92-500-X). Ottawa: Statistics Canada. https://www150.statcan.gc.ca/n1/en/catalogue/92-500-X](https://www150.statcan.gc.ca/n1/en/catalogue/92-500-X) |
| Landsat Normalized Difference Vegetation Index | NDVI (averaged annually) | 30 m | 2000–2024 | Vermote, E., Justice, C., Claverie, M., & Franch, B. (2016). Preliminary analysis of the performance of the Landsat 8/OLI land surface reflectance product. Remote Sensing of Environment, 185, 46–56. |
| Shuttle Radar Topography Mission (SRTM) | Elevation and slope | 30 m | NA | [Farr, T.G., et al. (2007). The Shuttle Radar Topography Mission. Reviews of Geophysics, 45, RG2004. https://doi.org/10.1029/2005RG000183](https://doi.org/10.1029/2005RG000183) |

Supplementary Table S2. Treatment of correlated covariates and △BIC (Bayesian Information Criterion) for elevation or slope selection.

| **Study area** | **Collinear covariates** | **Solution** | **Elevation/Slope selection** |
| --- | --- | --- | --- |
| Atlanta | Distance to forest, VIF > 3. | Remove distance to forest | Slope: △BIC = 273.77 |
| Chicago | Distance to agriculture and zenith brightness with average radiance. Distance to agriculture with distance to forest and distance to wetland. Distance to grassland with distance to shrub. Distance to water with distance to shrub and distance to grassland. | Remove distance to agriculture, distance to forest, distance to shrub, distance to grassland, and zenith brightness. | NA |
| Denver | Distance developed with distance to roads. | Remove distance to roads. | Slope: △BIC = 99.60 |
| Edmonton | None | NA | Slope: △BIC= 2283.08 |
| Los Angeles | Zenith brightness with average radiance. Distance to shrub, VIF > 3. | Remove zenith brightness and distance to shrub. | Slope: △BIC = 168.30 |
| Georgia-South Carolina | Distance developed with distance to roads. | Remove distance to roads. | Elevation: △BIC = 376.81 |
| Ohio | Zenith brightness with average radiance and distance to roads and distance to developed | Remove zenith brightness and distance to roads | Elevation: △BIC = 180.59 |
| Prince Edward County | Distance developed with distance to roads. Zenith brightness with average radiance. | Remove distance to roads and zenith brightness. | Elevation: △BIC =126.07 |

Supplementary Table S3. Bayesian Information Criterion (BIC) scores, △BIC, and model weights for all 64 models tested to assess coyote response to ALAN. Splines with 4 knots have 3 degrees of freedom (df) and models with 3 knots have 2 degrees of freedom.

| **Study area** | **Hypothesis** | **Age Class** | **BIC** | **△ BIC** | **Model weight** |
| --- | --- | --- | --- | --- | --- |
| Atlanta, Georgia | **Spline (df = 3)** | **Subadult** | **387477** | **0** | **1** |
|  | Quadratic | Subadult | 387723.7 | 246.7 | 0 |
|  | Spline (df = 2) | Subadult | 387726.8 | 249.8 | 0 |
|  | Linear | Subadult | 388096.7 | 619.72 | 0 |
|  | **Spline (df = 3)** | **Adult** | **993385.7** | **0** | **1** |
|  | Spline (df = 2) | Adult | 993470.4 | 84.66 | 0 |
|  | Quadratic | Adult | 993481.7 | 95.98 | 0 |
|  | Linear | Adult | 993936.2 | 550.54 | 0 |
| Chicago, Illinois | **Quadratic** | **Subadult** | **229908.2** | **0** | **1** |
|  | Spline (df = 2) | Subadult | 229958.6 | 50.4 | 0 |
|  | Spline (df = 3) | Subadult | 229959.7 | 51.43 | 0 |
|  | Linear | Subadult | 229991.3 | 83.02 | 0 |
|  | **Spline (df = 3)** | **Adult** | **809580** | **0** | **1** |
|  | Quadratic | Adult | 809690.7 | 110.75 | 0 |
|  | Spline (df = 2) | Adult | 809704.4 | 124.41 | 0 |
|  | Linear | Adult | 809723.2 | 143.27 | 0 |
| Denver, Colorado | **Spline (df = 3)** | **Subadult** | **221966.9** | **0** | **1** |
|  | Spline (df = 2) | Subadult | 221989.5 | 22.59 | 0 |
|  | Linear | Subadult | 221992.3 | 25.39 | 0 |
|  | Quadratic | Subadult | 221994.2 | 27.31 | 0 |
|  | **Spline (df = 3)** | **Adult** | **199592.7** | **0** | **1** |
|  | Linear | Adult | 199644.1 | 51.37 | 0 |
|  | Spline (df = 2) | Adult | 199654.8 | 62.09 | 0 |
|  | Quadratic | Adult | 199655.6 | 62.82 | 0 |
| Edmonton, Alberta | **Spline (df = 3)** | **Subadult** | **225045** | **0** | **1** |
|  | Quadratic | Subadult | 226512.8 | 1467.79 | 0 |
|  | Spline (df = 2) | Subadult | 226618.4 | 1573.36 | 0 |
|  | Linear | Subadult | 227732.1 | 2687.11 | 0 |
|  | **Spline (df = 3)** | **Adult** | **216914.3** | **0** | **1** |
|  | Spline (df = 2) | Adult | 216978.2 | 63.93 | 0 |
|  | Quadratic | Adult | 216993.1 | 78.84 | 0 |
|  | Linear | Adult | 217139.3 | 225.02 | 0 |
| Georgia-South Carolina | **Spline (df = 3)** | **Subadult** | **666244.2** | **0** | **1** |
|  | Spline (df = 2) | Subadult | 666287.8 | 43.61 | 0 |
|  | Quadratic | Subadult | 666288.1 | 43.93 | 0 |
|  | Linear | Subadult | 666302.9 | 58.79 | 0 |
|  | **Spline (df = 3)** | **Adult** | **392431.8** | **0** | **1** |
|  | Spline (df = 2) | Adult | 392478.7 | 46.93 | 0 |
|  | Quadratic | Adult | 392496.5 | 64.66 | 0 |
|  | Linear | Adult | 392637.7 | 205.93 | 0 |
| Los Angeles, California | **Quadratic** | **Subadult** | **199271.1** | **0** | **0.725** |
|  | Spline (df = 2) | Subadult | 199273.1 | 1.99 | 0.267 |
|  | Spline (df = 3) | Subadult | 199280.1 | 9.08 | 0.008 |
|  | Linear | Subadult | 199319.8 | 48.73 | 0 |
|  | **Spline (df = 3)** | **Adult** | **881089.3** | **0** | **1** |
|  | Spline (df = 2) | Adult | 881949.3 | 860.01 | 0 |
|  | Quadratic | Adult | 881950.6 | 861.35 | 0 |
|  | Linear | Adult | 882256.2 | 1166.92 | 0 |
| Ohio | **Spline (df = 2)** | **Subadult** | **144863.2** | **0** | **0.983** |
|  | Spline (df = 3) | Subadult | 144871.3 | 8.1 | 0.017 |
|  | Quadratic | Subadult | 144888.1 | 24.99 | 0 |
|  | Linear | Subadult | 144966.5 | 103.37 | 0 |
|  | **Linear** | **Adult** | **110266.1** | **0** | **0.99** |
|  | Quadratic | Adult | 110276.7 | 10.54 | 0.005 |
|  | Spline (df = 2) | Adult | 110276.8 | 10.68 | 0.005 |
|  | Spline (df = 3) | Adult | 110282.9 | 16.73 | 0 |
| Prince Edward County, Ontario | **Spline (df = 3)** | **Subadult** | **132439.3** | **0** | **0.996** |
|  | Quadratic | Subadult | 132451.6 | 12.31 | 0.002 |
|  | Spline (df = 2) | Subadult | 132452.2 | 12.89 | 0.002 |
|  | Linear | Subadult | 132471.2 | 31.9 | 0 |
|  | **Spline (df = 2)** | **Adult** | **158101.3** | **0** | **0.993** |
|  | Spline (df = 3) | Adult | 158112.4 | 11.09 | 0.004 |
|  | Quadratic | Adult | 158113 | 11.7 | 0.003 |
|  | Linear | Adult | 158162.4 | 61.15 | 0 |

Supplementary Table S4. Coefficient estimates, standard errors (SE), and 95% confidence interval values for the top-ranked models for adults and subadults in Atlanta, Georgia. Average radiance was modeled using a natural cubic spline with 3 degrees of freedom, with interior knots at the 33rd and 67th percentiles and boundary knots at the minimum and maximum of the observed values. For natural cubic splines, the coefficients cannot be interpreted alone. The effect of radiance is the combination of basis functions together, so it’s best understood by plotting predicted values across the range of radiance (see Figure 2). Where confidence intervals cross zero, the covariate is not significant. For all distance covariates, a positive value represents a negative association, and a negative value represents a positive association.

|  | **Adult** | | | |  | **Subadult** | | | |
| --- | --- | --- | --- | --- | --- | --- | --- | --- | --- |
| **Covariate** | **Estimate** | **SE** | **Lower CI** | **Upper CI** |  | **Estimate** | **SE** | **Lower CI** | **Upper CI** |
| (Intercept) | -11.57 | 0.04 | -11.65 | -11.49 |  | -12.28 | 0.05 | -12.37 | -12.18 |
| Natural cubic spline (Average radiance) 1 | 0.8 | 0.07 | 0.67 | 0.94 |  | 2.25 | 0.07 | 2.11 | 2.39 |
| Natural cubic spline (Average radiance) 2 | -0.28 | 0.2 | -0.67 | 0.12 |  | 4.36 | 0.12 | 4.13 | 4.59 |
| Natural cubic spline (Average radiance) 3 | -2.65 | 0.39 | -3.42 | -1.88 |  | 3.7 | 0.16 | 3.39 | 4.02 |
| Distance to developed | 0 | 0.01 | -0.01 | 0.01 |  | -0.02 | 0.01 | -0.04 | -0.01 |
| Distance to shrub | 0.01 | 0.01 | -0.01 | 0.02 |  | -0.09 | 0.01 | -0.1 | -0.08 |
| Distance to grassland | -0.12 | 0 | -0.12 | -0.11 |  | -0.07 | 0.01 | -0.09 | -0.06 |
| Distance to wetland | 0.07 | 0.01 | 0.06 | 0.08 |  | 0.07 | 0.01 | 0.04 | 0.09 |
| Distance to agriculture | 0.03 | 0.01 | 0.02 | 0.04 |  | 0.07 | 0.01 | 0.06 | 0.09 |
| Distance to water | 0.16 | 0.01 | 0.14 | 0.17 |  | -0.1 | 0.01 | -0.12 | -0.09 |
| NDVI | 0.65 | 0.01 | 0.63 | 0.66 |  | 0.74 | 0.01 | 0.72 | 0.76 |
| Distance to roads | 0.5 | 0.01 | 0.49 | 0.51 |  | 0.35 | 0.01 | 0.33 | 0.38 |
| Zenith brightness | 0.23 | 0.01 | 0.21 | 0.25 |  | 0.11 | 0.02 | 0.07 | 0.14 |
| Slope | 0.01 | 0 | 0 | 0.02 |  | -0.02 | 0.01 | -0.04 | -0.01 |

Supplementary Table S5. Coefficient estimates, standard errors (SE), and 95% confidence interval values for the top-ranked models for adults and subadults in Chicago, Illinois. The top-ranked model for subadults was a quadratic fit for the average radiance covariate. For adults, average radiance was modeled using a natural cubic spline with 3 degrees of freedom, with interior knots at the 33rd and 67th percentiles and boundary knots at the minimum and maximum of the observed values. For natural cubic splines, the coefficients cannot be interpreted alone. The effect of radiance is the combination of basis functions together, so it’s best understood by plotting predicted values across the range of radiance (see Figure 2). Where confidence intervals cross zero, the covariate is not significant. For all distance covariates, a positive value represents a negative association, and a negative value represents a positive association.

|  | **Adult** | | | |  | **Subadult** | | | |
| --- | --- | --- | --- | --- | --- | --- | --- | --- | --- |
| **Covariate** | **Estimate** | **SE** | **Lower CI** | **Upper CI** |  | **Estimate** | **SE** | **Lower CI** | **Upper CI** |
| (Intercept) | -10.70 | 0.04 | -10.78 | -10.63 |  | -11.06 | 0.21 | -11.47 | -10.64 |
| Natural cubic spline (Average radiance) 1 | 0.37 | 0.07 | 0.24 | 0.50 |  | NA | NA | NA | NA |
| Natural cubic spline (Average radiance) 2 | -0.99 | 0.09 | -1.16 | -0.82 |  | NA | NA | NA | NA |
| Natural cubic spline (Average radiance) 3 | -1.24 | 0.12 | -1.47 | -1.02 |  | NA | NA | NA | NA |
| Average radiance (linear) | NA | NA | NA | NA |  | -0.54 | 0.04 | -0.62 | -0.46 |
| Average radiance (quadratic) | NA | NA | NA | NA |  | 0.13 | 0.01 | 0.11 | 0.16 |
| Distance to developed | 0.14 | 0.01 | 0.12 | 0.16 |  | 0.11 | 0.02 | 0.08 | 0.15 |
| Distance to wetland | -0.02 | 0.01 | -0.03 | 0.00 |  | -0.10 | 0.01 | -0.12 | -0.08 |
| Distance to water | 0.01 | 0.01 | 0.00 | 0.03 |  | -0.04 | 0.02 | -0.08 | -0.01 |
| NDVI | 0.12 | 0.01 | 0.11 | 0.14 |  | 0.31 | 0.01 | 0.29 | 0.34 |
| Distance to roads | -0.26 | 0.01 | -0.28 | -0.25 |  | -0.27 | 0.01 | -0.29 | -0.24 |

Supplementary Table S6. Coefficient estimates, standard errors (SE), and 95% confidence interval values for the top-ranked models for adults and subadults in Denver, Colorado. Average radiance was modeled using a natural cubic spline with 3 degrees of freedom, with interior knots at the 33rd and 67th percentiles and boundary knots at the minimum and maximum of the observed values. The effect of radiance is the combination of basis functions together, so it’s best understood by plotting predicted values across the range of radiance (see Figure 2). Where confidence intervals cross zero, the covariate is not significant. For all distance covariates, a positive value represents a negative association, and a negative value represents a positive association.

|  | **Adult** | | | |  | **Subadult** | | | |
| --- | --- | --- | --- | --- | --- | --- | --- | --- | --- |
| **Covariate** | **Estimate** | **SE** | **Lower CI** | **Upper CI** |  | **Estimate** | **SE** | **Lower CI** | **Upper CI** |
| (Intercept) | -11.08 | 0.20 | -11.47 | -10.69 |  | -11.02 | 0.10 | -11.22 | -10.82 |
| Natural cubic spline (Average radiance) 1 | -0.54 | 0.10 | -0.75 | -0.34 |  | -0.84 | 0.14 | -1.10 | -0.57 |
| Natural cubic spline (Average radiance) 2 | 0.71 | 0.15 | 0.41 | 1.01 |  | 1.81 | 0.26 | 1.30 | 2.31 |
| Natural cubic spline (Average radiance) 3 | 0.61 | 0.18 | 0.25 | 0.97 |  | 3.71 | 0.49 | 2.74 | 4.68 |
| Distance to developed | -0.26 | 0.02 | -0.31 | -0.22 |  | -0.33 | 0.02 | -0.37 | -0.29 |
| Distance to forest | -0.02 | 0.01 | -0.04 | 0.01 |  | -0.12 | 0.01 | -0.15 | -0.10 |
| Distance to shrub | -0.43 | 0.02 | -0.46 | -0.39 |  | -0.36 | 0.01 | -0.38 | -0.33 |
| Distance to grassland | -0.56 | 0.02 | -0.60 | -0.53 |  | -0.52 | 0.01 | -0.54 | -0.49 |
| Distance to wetland | -0.33 | 0.01 | -0.35 | -0.31 |  | -0.35 | 0.01 | -0.37 | -0.33 |
| Distance to agriculture | -0.24 | 0.03 | -0.29 | -0.19 |  | -0.44 | 0.02 | -0.47 | -0.41 |
| Distance to water | 0.00 | 0.01 | -0.02 | 0.03 |  | -0.20 | 0.01 | -0.22 | -0.17 |
| NDVI | 0.1 | 0.01 | 0.07 | 0.12 |  | 0.20 | 0.01 | 0.18 | 0.22 |
| Zenith brightness | -0.35 | 0.04 | -0.43 | -0.27 |  | -0.07 | 0.03 | -0.13 | -0.01 |
| Slope | 0.01 | 0.01 | -0.02 | 0.03 |  | 0.11 | 0.01 | 0.09 | 0.13 |

Supplementary Table S7. Coefficient estimates, standard errors (SE), and 95% confidence interval values for the top-ranked models for adults and subadults in Edmonton, Alberta. Average radiance was modeled using a natural cubic spline with 3 degrees of freedom for subadults and adults. For the spline with 3 degrees of freedom, interior knots are at the 33rd and 67th percentiles and boundary knots are at the minimum and maximum of the observed values. For natural cubic splines, the coefficients cannot be interpreted alone. The effect of radiance is the combination of basis functions together, so it’s best understood by plotting predicted values across the range of radiance (see Figure 2). Where confidence intervals cross zero, the covariate is not significant. For all distance covariates, a positive value represents a negative association, and a negative value represents a positive association.

|  | **Adult** | | | |  | **Subadult** | | | |
| --- | --- | --- | --- | --- | --- | --- | --- | --- | --- |
| **Covariate** | **Estimate** | **SE** | **Lower CI** | **Upper CI** |  | **Estimate** | **SE** | **Lower CI** | **Upper CI** |
| (Intercept) | -12.26 | 0.15 | -12.56 | -11.97 |  | -17.78 | 0.26 | -18.29 | -17.27 |
| Natural cubic spline (Average radiance) 1 | 0.52 | 0.09 | 0.34 | 0.7 |  | 0.76 | 0.12 | 0.52 | 0.99 |
| Natural cubic spline (Average radiance) 2 | 2.09 | 0.23 | 1.64 | 2.54 |  | 11.19 | 0.4 | 10.4 | 11.98 |
| Natural cubic spline (Average radiance) 3 | -0.15 | 0.19 | -0.52 | 0.21 |  | 2.57 | 0.29 | 2.01 | 3.13 |
| Distance to developed | -0.13 | 0.02 | -0.17 | -0.09 |  | -0.76 | 0.02 | -0.79 | -0.72 |
| Distance to forest | -0.35 | 0.02 | -0.38 | -0.32 |  | -0.96 | 0.02 | -0.99 | -0.93 |
| Distance to shrub | 0.16 | 0.01 | 0.13 | 0.18 |  | -0.03 | 0.01 | -0.06 | -0.01 |
| Distance to grassland | -0.03 | 0.01 | -0.06 | -0.01 |  | -0.6 | 0.01 | -0.61 | -0.58 |
| Distance to wetland | -0.08 | 0.01 | -0.1 | -0.06 |  | 0.2 | 0.01 | 0.18 | 0.22 |
| Distance to agriculture | -0.32 | 0.01 | -0.34 | -0.29 |  | -0.33 | 0.02 | -0.36 | -0.3 |
| Distance to water | 0.02 | 0.02 | -0.01 | 0.05 |  | -0.31 | 0.02 | -0.34 | -0.27 |
| NDVI | 0.59 | 0.02 | 0.56 | 0.62 |  | 0.47 | 0.02 | 0.44 | 0.5 |
| Distance to roads | 0.08 | 0.01 | 0.05 | 0.11 |  | 0.36 | 0.02 | 0.33 | 0.4 |
| Zenith brightness | 0.38 | 0.03 | 0.33 | 0.44 |  | 0.13 | 0.02 | 0.09 | 0.17 |
| Slope | 0.14 | 0.01 | 0.13 | 0.16 |  | 0.1 | 0.01 | 0.08 | 0.12 |

Supplementary Table S8. Coefficient estimates, standard errors (SE), and 95% confidence interval values for the top-ranked models for adults and subadults in Los Angeles, California. Average radiance was modeled using a natural cubic spline with 3 degrees of freedom for adults, and a quadratic fit for subadults. For the spline with 3 degrees of freedom, interior knots are at the 33rd and 67th percentiles and boundary knots are at the minimum and maximum of the observed values. For natural cubic splines, the coefficients cannot be interpreted alone. The effect of radiance is the combination of basis functions together, so it’s best understood by plotting predicted values across the range of radiance (see Figure 2). Where confidence intervals cross zero, the covariate is not significant. For all distance covariates, a positive value represents a negative association, and a negative value represents a positive association.

|  | **Adult** | | | |  | **Subadult** | | | |
| --- | --- | --- | --- | --- | --- | --- | --- | --- | --- |
| **Covariate** | **Estimate** | **SE** | **Lower CI** | **Upper CI** |  | **Estimate** | **SE** | **Lower CI** | **Upper CI** |
| (Intercept) | -11.71 | 0.05 | -11.81 | -11.61 |  | -10.98 | 0.08 | -11.14 | -10.82 |
| Natural cubic spline (Average radiance) 1 | -0.08 | 0.06 | -0.20 | 0.04 |  | NA | NA | NA | NA |
| Natural cubic spline (Average radiance) 2 | 2.05 | 0.10 | 1.86 | 2.24 |  | NA | NA | NA | NA |
| Natural cubic spline (Average radiance) 3 | 0.72 | 0.17 | 0.39 | 1.05 |  | NA | NA | NA | NA |
| Average radiance (linear) | NA | NA | NA | NA |  | -0.19 | 0.04 | -0.26 | -0.11 |
| Average radiance (quadratic) | NA | NA | NA | NA |  | -0.14 | 0.02 | -0.18 | -0.10 |
| Distance to developed | 0.10 | 0.01 | 0.09 | 0.12 |  | 0.05 | 0.02 | 0.01 | 0.09 |
| Distance to forest | 0.04 | 0.01 | 0.03 | 0.06 |  | -0.12 | 0.01 | -0.15 | -0.09 |
| Distance to grassland | -0.08 | 0.01 | -0.10 | -0.07 |  | -0.02 | 0.01 | -0.05 | 0.01 |
| Distance to wetland | -0.09 | 0.01 | -0.10 | -0.08 |  | 0.30 | 0.04 | 0.22 | 0.37 |
| Distance to agriculture | -0.08 | 0.01 | -0.10 | -0.07 |  | 0.06 | 0.05 | -0.03 | 0.15 |
| Distance to water | -0.09 | 0.01 | -0.10 | -0.08 |  | -0.19 | 0.01 | -0.21 | -0.18 |
| NDVI | 0.28 | 0.01 | 0.27 | 0.29 |  | 0.15 | 0.01 | 0.12 | 0.18 |
| Distance to roads | 0.08 | 0.01 | 0.07 | 0.09 |  | 0.11 | 0.01 | 0.08 | 0.14 |
| Slope | 0.04 | 0.01 | 0.02 | 0.05 |  | -0.07 | 0.01 | -0.09 | -0.04 |

Supplementary Table S9. Coefficient estimates, standard errors (SE), and 95% confidence interval values for the top-ranked models for adults and subadults in Georgia-South Carolina. Average radiance was modeled using a natural cubic spline with 3 degrees of freedom for both adults and subadults, with interior knots at the 33rd and 67th percentiles and boundary knots at the minimum and maximum of the observed values. For natural cubic splines, the coefficients cannot be interpreted alone. The effect of radiance is the combination of basis functions together, so it’s best understood by plotting predicted values across the range of radiance (see Figure 2).Where confidence intervals cross zero, the covariate is not significant. For all distance covariates, a positive value represents a negative association, and a negative value represents a positive association.

|  | **Adult** | | | |  | **Subadult** | | | |
| --- | --- | --- | --- | --- | --- | --- | --- | --- | --- |
| **Covariate** | **Estimate** | **SE** | **Lower CI** | **Upper CI** |  | **Estimate** | **SE** | **Lower CI** | **Upper CI** |
| (Intercept) | -11.27 | 0.07 | -11.41 | -11.13 |  | -11.13 | 0.05 | -11.22 | -11.03 |
| Natural cubic spline (Average radiance) 1 | 1.38 | 0.19 | 1.02 | 1.75 |  | 0.75 | 0.30 | 0.16 | 1.33 |
| Natural cubic spline (Average radiance) 2 | -4.10 | 0.71 | -5.49 | -2.71 |  | -3.19 | 1.10 | -5.35 | -1.04 |
| Natural cubic spline (Average radiance) 3 | -10.54 | 1.51 | -13.50 | -7.57 |  | -7.97 | 2.33 | -12.54 | -3.40 |
| Distance to developed | -0.02 | 0.01 | -0.04 | 0.00 |  | 0.06 | 0.01 | 0.04 | 0.07 |
| Distance to forest | -0.06 | 0.01 | -0.09 | -0.03 |  | -0.04 | 0.01 | -0.06 | -0.02 |
| Distance to shrub | -0.14 | 0.01 | -0.16 | -0.12 |  | -0.06 | 0.01 | -0.07 | -0.04 |
| Distance to grassland | -0.09 | 0.01 | -0.11 | -0.07 |  | -0.14 | 0.01 | -0.16 | -0.13 |
| Distance to wetland | 0.01 | 0.01 | -0.01 | 0.03 |  | -0.05 | 0.01 | -0.06 | -0.03 |
| Distance to agriculture | -0.29 | 0.01 | -0.31 | -0.26 |  | -0.32 | 0.01 | -0.34 | -0.30 |
| Distance to water | -0.01 | 0.01 | -0.04 | 0.01 |  | 0.09 | 0.01 | 0.08 | 0.11 |
| NDVI | 0.12 | 0.01 | 0.09 | 0.14 |  | 0.08 | 0.01 | 0.06 | 0.10 |
| Zenith brightness | -0.29 | 0.04 | -0.37 | -0.22 |  | 0.06 | 0.01 | 0.04 | 0.07 |
| Elevation | 0.23 | 0.02 | 0.18 | 0.27 |  | 0.04 | 0.01 | 0.02 | 0.06 |

Supplementary Table S10. Coefficient estimates, standard errors (SE), and 95% confidence interval values for the top-ranked models for adults and subadults in Ohio. The top-ranked model for adults was a linear relationship for the average radiance covariate. Average radiance was modeled using a natural cubic spline with 2 degrees of freedom for subadults, with an interior knot at the median and boundary knots at the minimum and maximum of the observed values. The effect of radiance is the combination of both basis functions together, so it’s best understood by plotting predicted values across the range of radiance (see Figure 2). Where confidence intervals cross zero, the covariate is not significant. For all distance covariates, a positive value represents a negative association, and a negative value represents a positive association.

|  | **Adult** | | | |  | **Subadult** | | | |
| --- | --- | --- | --- | --- | --- | --- | --- | --- | --- |
| **Covariate** | **Estimate** | **SE** | **Lower CI** | **Upper CI** |  | **Estimate** | **SE** | **Lower CI** | **Upper CI** |
| (Intercept) | -11.13 | 0.13 | -11.38 | -10.87 |  | -10.78 | 0.11 | -10.99 | -10.57 |
| Natural cubic spline (Average radiance) 1 | NA | NA | NA | NA |  | 1.36 | 0.24 | 0.89 | 1.82 |
| Natural cubic spline (Average radiance) 2 | NA | NA | NA | NA |  | 4.94 | 0.25 | 4.46 | 5.43 |
| Average radiance (linear) | -0.18 | 0.04 | -0.27 | -0.10 |  | NA | NA | NA | NA |
| Distance to developed | 0.15 | 0.04 | 0.08 | 0.22 |  | 0.37 | 0.03 | 0.31 | 0.44 |
| Distance to forest | -0.60 | 0.04 | -0.69 | -0.52 |  | -0.18 | 0.04 | -0.27 | -0.10 |
| Distance to shrub | -0.19 | 0.01 | -0.21 | -0.17 |  | 0.06 | 0.02 | 0.02 | 0.09 |
| Distance to grassland | -0.23 | 0.01 | -0.26 | -0.21 |  | -0.02 | 0.01 | -0.05 | 0.01 |
| Distance to wetland | -0.21 | 0.01 | -0.24 | -0.19 |  | -0.05 | 0.02 | -0.09 | -0.01 |
| Distance to agriculture | -0.65 | 0.04 | -0.73 | -0.56 |  | -0.31 | 0.04 | -0.39 | -0.23 |
| Distance to water | -0.12 | 0.02 | -0.15 | -0.09 |  | 0.12 | 0.02 | 0.07 | 0.16 |
| NDVI | 0.18 | 0.02 | 0.14 | 0.22 |  | 0.36 | 0.02 | 0.32 | 0.40 |
| Elevation | -0.48 | 0.04 | -0.57 | -0.39 |  | -0.38 | 0.03 | -0.44 | -0.32 |

Supplementary Table S11. Coefficient estimates, standard errors (SE), and 95% confidence interval values for the top-ranked models for adults and subadults in Prince Edward County, Ontario. Average radiance was modeled using a natural cubic spline with 3 degrees of freedom for adults, and a natural cubic spline with 2 degrees of freedom for subadults. For the spline with 3 degrees of freedom, interior knots are at the 33rd and 67th percentiles and boundary knots are at the minimum and maximum of the observed values. The natural cubic spline with 2 degrees of freedom has an interior knot at the median and boundary knots at the minimum and maximum of the observed values. For the natural cubic splines, the coefficients cannot be interpreted alone. The effect of radiance is the combination of both basis functions together, so it’s best understood by plotting predicted values across the range of radiance (see Figure 2). Where confidence intervals cross zero, the covariate is not significant. For all distance covariates, a positive value represents a negative association, and a negative value represents a positive association.

|  | **Adult** | | | |  | **Subadult** | | | |
| --- | --- | --- | --- | --- | --- | --- | --- | --- | --- |
| **Covariate** | **Estimate** | **SE** | **Lower CI** | **Upper CI** |  | **Estimate** | **SE** | **Lower CI** | **Upper CI** |
| (Intercept) | -10.98 | 0.03 | -11.04 | -10.93 |  | -11.44 | 0.13 | -11.69 | -11.20 |
| Natural cubic spline (Average radiance) 1 | 0.83 | 0.30 | 0.23 | 1.42 |  | 1.42 | 0.74 | -0.04 | 2.88 |
| Natural cubic spline (Average radiance) 2 | -4.42 | 0.84 | -6.07 | -2.77 |  | -10.93 | 4.71 | -20.17 | -1.70 |
| Natural cubic spline (Average radiance) 3 | NA | NA | NA | NA |  | -24.93 | 9.90 | -44.32 | -5.53 |
| Distance to developed | -0.09 | 0.02 | -0.12 | -0.06 |  | -0.06 | 0.02 | -0.09 | -0.02 |
| Distance to forest | -0.26 | 0.03 | -0.31 | -0.21 |  | -0.26 | 0.03 | -0.32 | -0.20 |
| Distance to shrub | -0.14 | 0.01 | -0.17 | -0.12 |  | -0.18 | 0.01 | -0.21 | -0.15 |
| Distance to grassland | -0.06 | 0.01 | -0.09 | -0.04 |  | -0.07 | 0.01 | -0.10 | -0.05 |
| Distance to wetland | -0.04 | 0.01 | -0.07 | -0.02 |  | 0.03 | 0.02 | -0.01 | 0.07 |
| Distance to agriculture | -0.33 | 0.03 | -0.39 | -0.28 |  | -0.31 | 0.03 | -0.37 | -0.25 |
| Distance to water | -0.25 | 0.01 | -0.28 | -0.23 |  | 0.01 | 0.02 | -0.03 | 0.05 |
| NDVI | 0.14 | 0.01 | 0.11 | 0.17 |  | 0.00 | 0.02 | -0.03 | 0.03 |
| Elevation | -0.22 | 0.02 | -0.25 | -0.18 |  | -0.04 | 0.02 | -0.07 | -0.01 |

Supplementary Table S12. Sampling information for each study area.

| **Study area classification** |  | **Atlanta** | |  | **Denver** | |  | **Edmonton** | |  | **Los Angeles** | |  | **Chicago** | | | |
| --- | --- | --- | --- | --- | --- | --- | --- | --- | --- | --- | --- | --- | --- | --- | --- | --- | --- |
| Urban | **Age class** | **GPS-collar n** | **Used locations n** |  | **GPS-collar n** | **Used locations n** |  | **GPS-collar n** | **Used locations n** |  | **GPS-collar n** | **Used locations n** |  | **GPS-collar n** | **VHF collar n** | **Total n** | **Used locations n** |
|  | Adult | 33 | 42960 |  | 8 | 8572 |  | 9 | 9459 |  | 37 | 37504 |  | 33 | 60 | 93 | 34395 |
|  | Subadult | 15 | 16789 |  | 15 | 9535 |  | 10 | 10275 |  | 7 | 8469 |  | 13 | 2 | 15 | 9827 |
|  | Total | 48 | 59749 |  | 23 | 18107 |  | 19 | 19734 |  | 44 | 45973 |  | 46 | 62 | 108 | 44222 |
|  |  | **Georgia-South Carolina** | |  | **Ohio** | |  | **Prince Edward County, ON** | |  |  |  |  |  |  |  |  |
| Rural | **Age class** | **GPS-collar n** | **Used locations n** |  | **GPS-collar n** | **Used locations n** |  | **GPS-collar n** | **Used locations n** |  |  |  |  |  |  |  |  |
|  | Adult | 17 | 16671 |  | 9 | 4690 |  | 40 | 6720 |  |  |  |  |  |  |  |  |
|  | Subadult | 35 | 28274 |  | 11 | 6128 |  | 27 | 5609 |  |  |  |  |  |  |  |  |
|  | Total | 52 | 44945 |  | 20 | 10818 |  | 67 | 12329 |  |  |  |  |  |  |  |  |

Supplementary Table S13. Mean, standard error (SE), and median periods of time that animals were collared per age class and study area.

|  |  |  | **Number of days animals were collared** | | |
| --- | --- | --- | --- | --- | --- |
| **Study Area** | **Age class** | **n** | **Mean** | **Standard error** | **Median** |
| Atlanta | Adult | 33 | 299.3 | 35.9 | 260.4 |
| Atlanta | Subadult | 15 | 195.3 | 49.5 | 99.0 |
| Chicago | Adult | 93 | 922.6 | 76.7 | 700.7 |
| Chicago | Subadult | 15 | 296.4 | 38.3 | 287.8 |
| Denver | Adult | 8 | 351.7 | 57.8 | 417.3 |
| Denver | Subadult | 15 | 261.0 | 49.3 | 219.3 |
| Edmonton | Adult | 9 | 147.7 | 32.0 | 142.3 |
| Edmonton | Subadult | 10 | 105.5 | 18.1 | 90.4 |
| Georgia-South Carolina | Adult | 17 | 404.4 | 23.4 | 446.3 |
| Georgia-South Carolina | Subadult | 35 | 357.9 | 20.1 | 335.2 |
| Los Angeles | Adult | 37 | 307.5 | 40.9 | 222.7 |
| Los Angeles | Subadult | 7 | 245.8 | 45.1 | 232.2 |
| Ohio | Adult | 9 | 181.0 | 61.2 | 89.1 |
| Ohio | Subadult | 11 | 216.9 | 30.4 | 255.3 |
| Prince Edward County | Adult | 40 | 193.8 | 15.4 | 187.6 |
| Prince Edward County | Subadult | 27 | 209.1 | 19.3 | 214.1 |
