## Supplemental Methods for "Light pollution and the flexible predator: Coyote habitat selection across illuminated landscapes"

Supplementary Methods

1.1 *Collaring*

We fit coyotes with Global Positioning System (GPS) collars, and in Chicago we fit coyotes with both very-high frequency (VHF) collars (Advanced Telemetry Systems, Isanti, Minnesota) and GPS collars. GPS collars used across studies included Vectronic GPS Plus or Vertex Lite 1-D Iridium collars (Vectronic Aerospace GmbH, Berlin, Germany), Lotek GPS 3300S, Insight S, Litetrack 330 Iridium, Litetrack 360+ Iridium, GPS 7000SU, WildCell SG GSM (Lotek Wireless Inc., Newmarket, Ontario, Canada), Tellus GSM collar (Followit, Lindesberg, Sweden), Impala GPS-GSM/GPRS-UHF and LYNX GPS-GSM/GPRS collars (Ecotone Telemetry, Gdynia, Poland), TGW-4400 collar (Telonics Inc., Mesa, Arizona), Sirtrack GPS Datalogger (Sirtrack Limited, Havelock North, New Zealand), and G2110L Iridium LITE/GPS and Quantum 4000 Enhanced GPS collars (Advanced Telemetry Systems, Isanti, Minnesota).

*1.2* *Ethical Statement*

All procedures followed the guidelines of the American Society of Mammalogists (Sikes et al., 2011). Chicago research was approved by The Ohio State University (IACUC ID: 2013A00000012-89 R1) and by the Illinois Department of Natural Resources (permit no.: IDNR W17.0122). Denver research was approved by the Institutional Animal Care and Use Committee (IACUC) at the National Wildlife Research Center (QA-1972). Atlanta research IACUC permission numbers were A2021 07-021-Y3-A4 and A2024 07-020-Y1-A0. Prince Edward County research was approved by the Trent University Animal Care Committee (protocol no. 10016) and by the Ontario Ministry of Natural Resources Wildlife Animal Care Committee (protocol nos. 10-219, 11-219, and 12-219). Edmonton research was performed in accordance with the guidelines of the University of Alberta Animal Care and Use Committee and the Canadian Council on Animal Care (Protocol no. 689905). Georgia-South Carolina research was approved by the University of Georgia IACUC (protocol A2014 08-25-R2 and A2015 05-004-45). Ohio research was approved by the Ohio State University IACUC (Protocol no. 2024A00000014). Los Angeles research was approved by the University of California, Merced IACUC (protocol AUP20-0007).

*1.3 VHF collar data processing*

In addition to using GPS-collared coyotes, we took advantage of a long-term dataset in Chicago generated using VHF-collars. To ensure sufficient data for VHF collared individuals in Chicago, we took a multistep approach. For individuals that were initially VHF-collared as pups (< 1 year) or yearlings (1-2 years), we advanced their age class on May 1 of the year following their capture date because most pups are born in the last three weeks of April (80% born by May 1; S.D.Gehrt, pers. obs.) in Chicago. The result was that pups were reassigned as yearlings, and yearlings were reassigned as adults. Pups and yearlings were considered subadults in the final dataset. We retained animals with a minimum of 100 locations within their respective age classes. These locations were used to generate 95% AKDE home ranges. Because during some years 15-min locations were collected at night, we subset the data to have a minimum of 2-hours between locations. Next, we retained only individuals with a minimum of 50 night locations to ensure sufficient nighttime data for our resource selection functions. These steps resulted in a VHF dataset of 60 adults and 2 subadults (n_total_ = 62). No individuals across study areas were sampled as both adults and subadults.
